# Distinct encoding of social competition by nucleus accumbens and prefrontal cortical dopamine signals

**DOI:** 10.64898/2026.12.10.772647

**Authors:** Albert Li, Amelia Johnson, Nayla Jimenez, Charles Ye, Meghan Cum, Sequioa Smith, Elizabeth Illescas-Huerta, Marisa M. Ponder, Sophie R. Dehaut, Barry Setlow, Shreya Saxena, Nancy Padilla-Coreano

**Affiliations:** University of Florida; Yale University; University of Florida College of Medicine

## Abstract

When resources are limited, social animals must interpret social contexts to decide whether to compete for food. In rodents, dominance and competitive behaviors are associated with higher dopamine (DA) concentrations in the nucleus accumbens core (NAcC) and medial prefrontal cortex (mPFC). How these DA dynamics shift in real time during competitive interactions has remained unclear. We recorded DA with the fluorescent sensor dLight in either NAcC or mPFC of male mice during passive social interactions and a competition task in which cagemates competed for a tone-cued reward. During passive interactions mPFC signaled saliency, while NAcC DA increased with novel or highly familiar partners. To test whether DA signals follow reward prediction error (RPE) models, we built a multi-agent reinforcement learning model. Actor-critic agents competed for cued rewards, and the critic evaluated reward outcome and past actions. *In vivo* NAcC DA matched *in silico* RPEs on winning trials but not on losing trials. Losing agents produced negative RPEs, while NAcC DA increased, especially on high-competition losses. NAcC DA also increased with competition intensity, was modulated by the previous trial’s outcome, and predicted current-trial outcomes. In contrast, mPFC DA increased on wins, did not change with competition intensity, and predicted outcomes for both the current and next trials. These results suggest that while NAcC and mPFC DA both signal social novelty and contribute to reward competition, DA timing and function differ between mesocortical (tonic, contextual signals) and mesolimbic DA (phasic learning and motivational signals).

## Introduction

For social animals and humans to thrive, they must navigate complex social contexts to maximize survival, health, and access to resources^1,2^. Social competition for resources, especially food, is a key context in which the ability to adjust social behavior is vital for survival. When resources are limited, dominant animals have priority access over subordinates, but subordinates may choose to expend extra energy and compete for the food to maintain good health. How the brain allows individuals to modulate competitive behavior based on internal state and social context remains poorly understood. Dopamine (DA), a critical neuromodulator involved in learning and goal-directed behavior^3–5^, has also been linked with several social functions across species^6^. Recent work shows that DA in the nucleus accumbens core (NAcC) is necessary for social novelty recognition and encodes social motivation and valence in the context of aggression and mating^7^. Dominance and competitive behaviors in rodents are associated with higher concentrations of DA in the NAcC and medial prefrontal cortex (mPFC)^8^. In non-human primates, DA transporter gene variations are linked to social rank and dominant cynomolgus macaques have higher levels of DA metabolites than subordinates^9,10^. Across species, the mPFC is critical in the control of competitive behaviors and encodes social rank^11,12^, and neural encoding of rewards - including in humans - is modulated by social context^13,14^. These data motivate investigation of how DA activity across circuits reflects social interactions, including social competition.

Two non-mutually exclusive models of DA function point to potential roles in social competition. First, ample evidence shows that DA tracks value and encodes reward prediction errors (RPEs) to influence future behavior^4^. In support of this model, ventral tegmental area DA neurons have been shown to facilitate social reward learning through prediction error signaling^15–17^. Second, DA modulates arousal and motivation, driving goal-oriented action^18–20^. Consistent with this model, DA signaling in the nucleus accumbens (NAc) may contribute to competitive behavior, as dominant rats have higher NAc DA concentrations^8^, and D2 receptor-positive NAcC neuron activity is necessary to win against cagemates in a tube test of territorial dominance^21^. Despite these distinct lines of evidence, it is unclear whether RPE or motivational goal-oriented signaling governs NAcC DA dynamics during social competition.

Even less is known about social functions of mesocortical DA. Using microdialysis, an earlier study showed that social interaction with novel animals increases mPFC DA^17^, but microdialysis lacks the temporal resolution to capture DA dynamics during rapidly changing social behavior. Interestingly, a recent study shows that downregulating mPFC D2 receptors in astrocytes prevents the formation of stable social hierarchies^22^. However, no study has recorded mPFC DA with high temporal resolution to investigate how mPFC DA represents social stimuli in real time and how it changes during social competitions for rewards.

To address these gaps in mesocortical and mesolimbic DA dynamics, we recorded extracellular DA using the fluorescent sensor dLight1.3b in either the NAcC or mPFC of male mice as they performed a standardized battery of social interactions and a social competition task in which they competed for a cued reward. We then designed a multi-agent reinforcement learning (MARL) model to mimic our social competition task in artificial agents that use RPEs to optimize their competitive behavior. Simulating an analogous competition task in artificial agents allows direct comparison between the RPEs computed by the agents and the DA signals recorded in mice. Comparing these signals can reveal whether and when DA signals reflect RPEs.

During passive social interactions, we found that NAcC DA was nonlinearly modulated by novelty and familiarity, whereas mPFC DA showed tonic responses that were not explained by familiarity alone. We also found that mPFC and NAcC DA signals diverged during social competition. NAcC DA signals conformed to RPE models during wins but not losses, and predicted trial outcome before tone onset and competition intensity during the tone. In contrast, mPFC DA signals increased only on winning trials but predicted both current and next trial outcomes. Together, these findings reveal a division of labor between mesolimbic and mesocortical DA signals in encoding social information, with NAcC DA reflecting moment-to-moment motivation, learning, and salience signals and mPFC DA providing temporally extended social salience and competitive signals.

## Results

We first asked whether DA in the mPFC and NAcC signals social novelty. We injected dLight1.3b and implanted optic fibers in either the NAcC or mPFC of male mice to record DA dynamics during free behavior (Figure 1a; Supp 1). In the habituation-dishabituation task, subject mice were exposed five times to the same unfamiliar intruder mouse (i1) in their home cage, followed by a novel mouse (i2; Figure 1b). We manually annotated social investigation, defined as close contact between the subject’s nose and any part of the intruder’s body (Figure 1c). Behaviorally, subject mice spent significantly more time investigating novel mice than familiar mice (Figure 1d,h). As expected from a recent study^7^, NAcC DA showed habituation across presentations, with the largest responses to the first presentation of each novel conspecific (Figure 1e-g; Supp 2a). mPFC DA showed a similar pattern, suggesting that it also signals social novelty, although the decrease between the first and second i1 presentations did not reach significance (Figure 1i-k; Supp 2c). NAcC DA responses during the first investigation bout correlated with total investigation time, suggesting that NAcC DA signals social motivation (Supp 2b). In contrast, mPFC DA did not correlate with total investigation time, suggesting that mPFC DA does not reflect overall social motivation (Supp 2d).

**Figure. 1.**
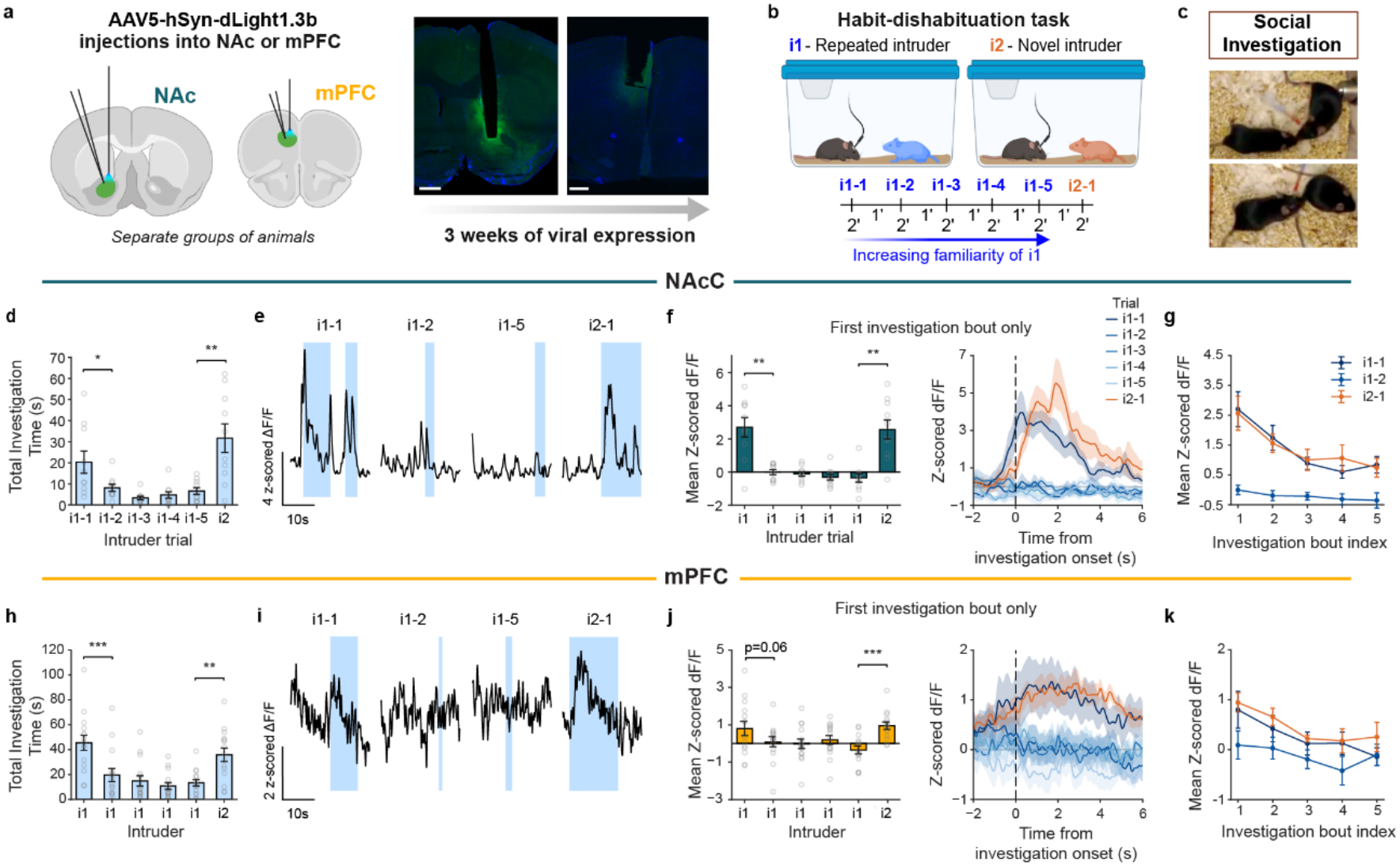
| Dopamine dynamics in the nucleus accumbens and medial prefrontal cortex during social habituation and dishabituation. **a.** Schematic of AAV5-hSyn- dLight1.3b injections into the nucleus accumbens core (NAcC) or medial prefrontal cortex (mPFC) in separate mice (left). Representative dLight1.3b expression and optic fiber placement (right). Scale bars: NAc, 800 µm; mPFC, 400 µm. **b.** Social habituation and dishabituation task consisting of five 2 min exposures to the same intruder (i1), separated by 1 min intervals, followed by a 2 min exposure to a novel intruder (i2). **c.** Representative images of social investigation. **d.** Total investigation time in NAc mice (*n* = 10) decreased between i1–1 and i1–2 (*t*(9) = 2.961, *P* = 0.0159) and increased between i1–5 and i2–1 (*t*(9) = −4.576, *P* = 0.00267). **e.** Representative NAc dopamine (DA) trace showing z- scored ΔF/F. Blue shading indicates social investigation. **f.** Mean z-scored ΔF/F during the first investigation bout (left) and corresponding peri-event time histograms (PETHs) aligned to investigation onset (right). NAc DA responses decreased between i1–1 and i1– 2 (*t*(9) = 4.222, *P* = 0.00223) and increased between i1–5 and i2–1 (*t*(9) = −4.859, *P* = 0.00180). **g.** Mean NAc DA responses across the first five investigation bouts of presentations i1–1, i1–2 and i2–1. **h.** Total investigation time in mPFC mice (*n* = 15) decreased between i1–1 and i1–2 (*t*(14) = 6.079, *P* = 5.68 × 10⁻⁵) and increased between i1–5 and i2–1 (*t*(14) = −3.916, *P* = 0.00155). **i.** Representative mPFC DA trace, as in **e**. **j.** mPFC DA responses and PETHs, as in **f**. Responses did not differ between i1–1 and i1– 2 (*t*(14) = 2.006, *P* = 0.0645) but increased between i1–5 and i2–1 (*t*(14) = −5.056, *P* = 0.000351). **k.** Mean mPFC DA responses across the first five investigation bouts, as in g. Data are presented as mean ± s.e.m., with points representing individual mice. Statistical comparisons used paired, two-sided *t* tests with Holm adjustment. All reported *P* values are adjusted. Panels a and b were created in BioRender; https://biorender.com/6acd86407 (2026).

To our knowledge, no study has recorded DA dynamics during interactions with same-sex long-term familiar conspecifics. We therefore asked how conspecific familiarity alters DA signals during brief, passive social interactions in the home cage. We first introduced an unfamiliar mouse (acquisition phase; Acq-ST) for 10 min, allowing the subject to become familiar with it. We then introduced three social agents, one at a time, in randomized order: a novel mouse, the recently encountered mouse (short-term familiar), and a long-term familiar agent, which was the subject’s cagemate (Figure 2a). As expected, subjects spent more time investigating novel agents (Acq-ST and novel agent; Figure 2b,e); however, DA responses in both regions differed from those in the habituation dishabituation task. Consistent with our prior experiment, NAcC DA was high during investigation of novel agents and low during investigation of short-term familiar agents.

**Figure. 2.**
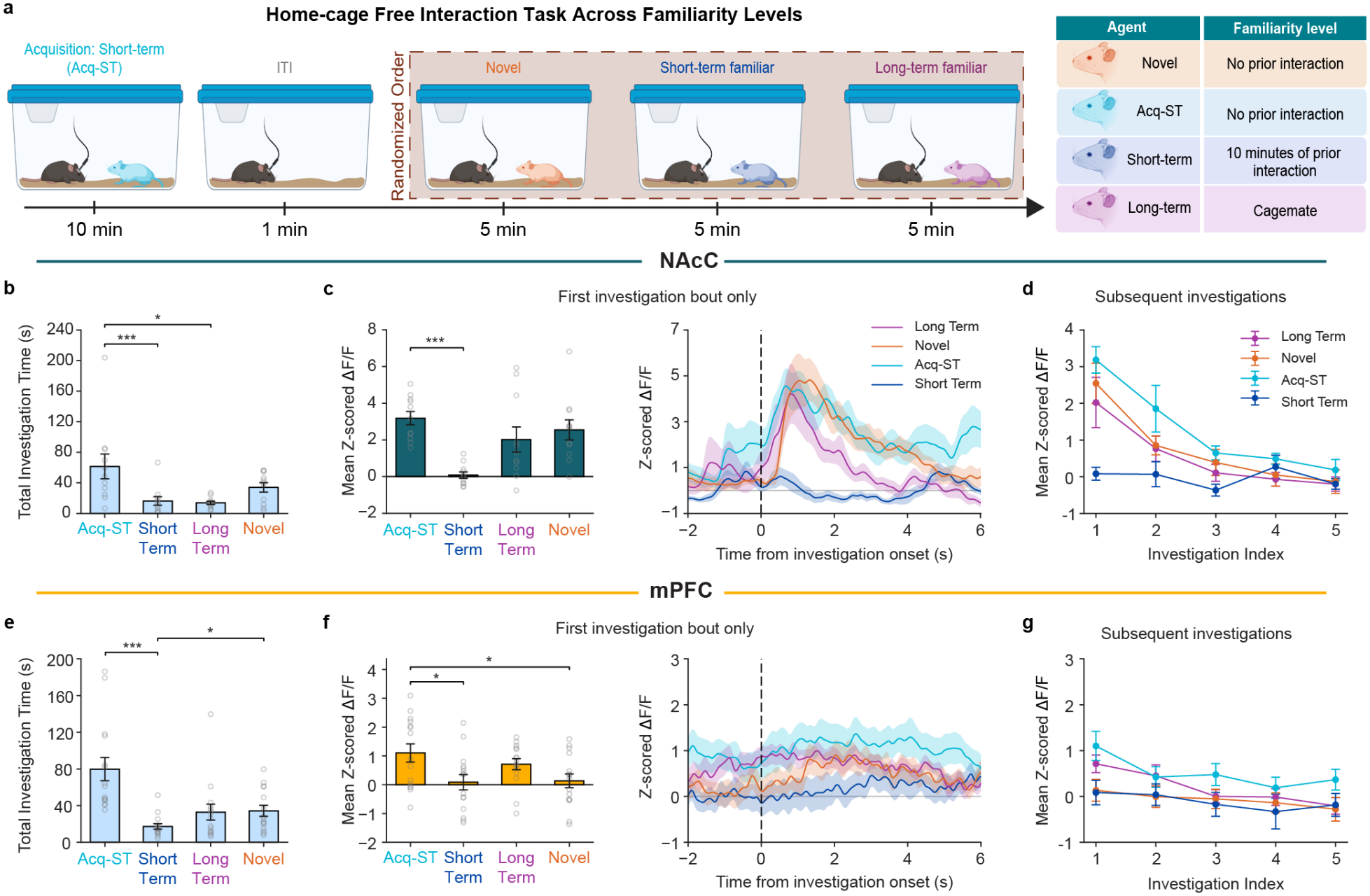
| Dopamine dynamics in the nucleus accumbens core and medial prefrontal cortex during home cage interaction across familiarity levels. **a.** Schematic of the home-cage free interaction task. After a 10 min acquisition phase with an unfamiliar mouse (Acq-ST) and a 1 min intertrial interval, subject mice were exposed for 5 min each, in randomized order, to a novel mouse, the short-term familiar mouse from the acquisition phase and a cagemate (long-term familiar). **b.** Total investigation time for each social agent in NAc mice (*n* = 11). Investigation time decreased from Acq-ST to Short Term (*t*(10) = 4.071, Holm-adjusted *P* = 0.00674) and from Acq-ST to Long Term (*t*(10) = 3.194, Holm-adjusted *P* = 0.0192). **c.** Mean z-scored ΔF/F during the first investigation bout of each partner presentation (left) and corresponding peri-event traces aligned to investigation onset (right) in NAc mice (n = 11). The DA signal decreased from Acq-ST to Short Term (t(10) = 9.989, Holm-adjusted P = 4.82 × 10⁻⁶). **d.** Mean z-scored ΔF/F across the first five investigation bouts of each intruder presentation in NAc mice. **e.**Total investigation time across home-cage partner presentations in mPFC mice (*n* = 15). Investigation time decreased from Acq-ST to Short Term (*t*(14) = 5.577, Holm-adjusted *P* = 0.000204), Long Term (*t*(14) = 3.345, Holm-adjusted *P* = 0.00962) and Novel (*t*(14) = 2.958, Holm-adjusted *P* = 0.0104). **f.** Mean z-scored ΔF/F during the first investigation bout of each partner presentation (left) and corresponding peri-event traces aligned to investigation onset (right) in mPFC mice (n = 15). The DA signal decreased from Acq-ST to Short Term (t(14) = 2.592, Holm-adjusted P = 0.0426) and Novel (t(14) = 2.869, Holm- adjusted P = 0.0372). **g.** Mean z-scored ΔF/F across the first five investigation bouts of each intruder presentation in mPFC mice. Data are presented as mean ± s.e.m., with individual mice represented by points in b, c, e and f. Statistical comparisons were performed using paired, two-sided t tests with Holm adjustment for multiple comparisons. All reported P values are Holm adjusted.

Strikingly, NAcC DA was also high during investigation of long-term familiar agents (Figure 2c-d) and did not significantly differ from a novel agent DA levels (t(10)=1.398, holm-adjusted P=0.384). In contrast, mPFC DA was high only for the first novel mouse (Acq-ST) and for the cagemate (Figure 2f). Interestingly, NAcC DA showed phasic responses to investigation bouts (Figure 2c; Supp 3b), while mPFC DA showed tonic differences across agents because DA elevations were present prior to investigation onset and did not increase further during or after the investigation bout (Figure 2f, Supp 3j). Despite this lack of phasic response to investigations, mPFC DA differed by agent (Figure 2f). Of note, the second novel mouse (Novel) did not elicit an mPFC DA response, suggesting that mPFC DA signals social salience rather than novelty per se. Furthermore, NAcC DA and mPFC DA responses during interaction with any agent, including the cagemate, did not correlate with the subject’s social rank (David’s score) in either region (Supp 3e-h,m-p). Overall, NAcC DA levels exhibited a U-shaped relationship with familiarity (high both when novel and highly familiar), whereas mPFC DA dynamics were more consistent with social salience signals.

Having established that both NAcC and mPFC DA signals respond to long-term familiar conspecifics, we next asked how these signals encode social competition between cagemates. We used a reward competition assay in which pairs of cagemates compete for a tone-cued liquid reward. This task has been well characterized and shows that competitive outcomes correlate with dominance in male C57 mice^23,24^. After individually learning that the tone predicted a sweetened liquid reward delivery, subject mice competed against each cagemate in two multi-trial sessions (Figure 3a). As expected, clear winner-loser relationships emerged, with the overall winner and loser of each session winning about 80% and 20% of trials, respectively (Figure 3b). Competition consisted of brief, frequent bouts of pushing and resisting at the reward port, which we term competitive bouts. These bouts became more frequent during the tone and peaked after reward delivery (Figure 3c, Supp 4a-b). Competitive intensity varied across trials, with some trials having no competitive bouts during tone and reward delivery windows (low competition trial) and other trials having one or more competitive bouts during the tone and reward (high competition trial). Across all recorded competition sessions, an average of 15% of trials were high competition (Figure 3d).

**Figure. 3.**
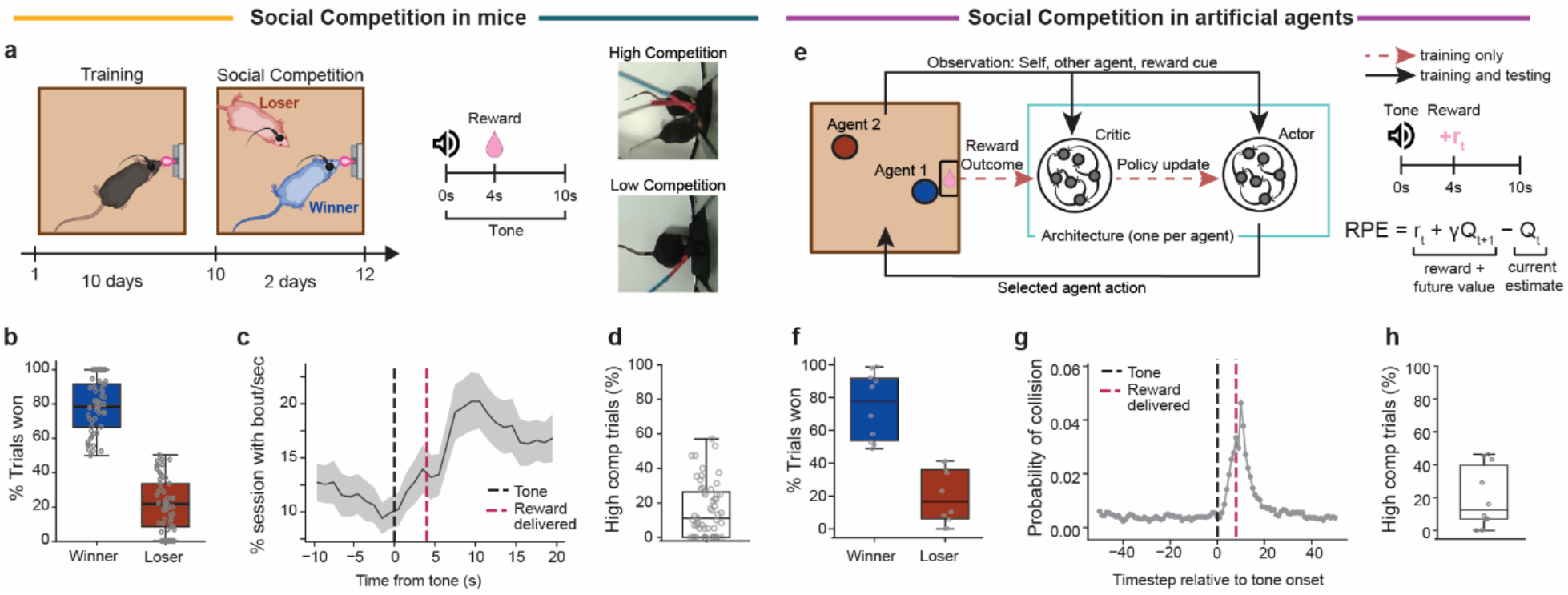
| Social competition during reward seeking in mice and artificial agents. a, Schematic of reward training and social competition. Mice were trained individually for 10 days and subsequently competed in pairs over 2 days. Reward was delivered 4 s after the onset of a 10 s tone. Representative images illustrate high and low competition trials. **b,** Percentage of trials won by the overall winner and loser within each mouse competition session (53 paired sessions). **c,** Temporal probability of an active competitive bout relative to tone onset across mouse competition sessions (mean ± s.e.m.). **d,** Percentage of contested trials per mouse competition session. **e,** Schematic of the actor–critic architecture used to model social competition between two artificial agents. Each agent received observations of itself, the opposing agent and the reward tone. Reward prediction error was calculated as *r_t_* + *γQ_t_*_+1_ − *Q_t_*, where *r_t_* is the immediate reward, *γ* is the discount factor and *Q_t_* is the estimated value and output from the critic. Dashed arrows indicate training only; solid arrows indicate training and testing. **f,** Percentage of trials won by the winning and losing agents within each model run (*n* = 10 runs). **g,** Probability of collision between artificial agents across simulation timesteps relative to tone onset. **h,** Percentage of contested trials per model run, defined as trials in which the distance between agents was 0.30 model units or less at reward delivery. In **c** and **g**, black and magenta dashed lines indicate tone onset and reward delivery, respectively. In **b, d, f** and **h**, boxes represent the median and interquartile range, and points represent individual observations.

Given DA’s established role in reward learning^3,4^, we next asked whether DA responses during social competition followed RPE models. To model RPEs, we used forward multi-agent reinforcement learning (MARL) to simulate a competition task in which artificial agents competed for cued rewards. Each artificial agent was trained independently with its own Actor-Critic reinforcement learning model. The critic network learns a function for the estimated value of an observed state and action and uses this value to train the Actor network to select higher valued actions. Here, the RPE constituted the training loss that trained the Actor model to select agent actions based on agent observations (Figure 3e; Supp 4d). During the training, the Actor updates its own learning with a temporal difference RPE – the difference between its past estimation of value and current reward outcome and its future estimation of value. After training, there were clear winner-loser agent relationships like those observed in mice, showing an average of 80-20 split in trials won by the overall winner and loser, respectively (Figure 3f). A small collision penalty discouraged agents from sharing the reward port area and encouraged competition (Methods). Agents collided at the reward port mostly around reward delivery (Figure 3g; Supp 4e), similar to the timing of competitive bouts in mice (Figure 3c). Across all simulations, an average of 15% of trials were contested by both agents, similar to the proportion of high competition trials in mice (Figure 3h). Recurrent connections in the neural networks and collision penalties were necessary for the artificial agents to compete in a manner that mimicked the mice (Supp 4f-h). Thus, agents in our MARL competition task behaved like male mice competing for rewards, providing a framework to test whether DA dynamics during social competition follow RPE models.

As expected, DA signals in both regions changed over the 10 days of tone-reward pairing prior to social competition. In the mPFC, DA signals to both the tone and reward increased across training, whereas in NAcC, peak DA signals shifted from the reward to the tone, consistent with RPE models^4^ (Supp Fig 5). To relate DA to learned behavior and trial outcome, we quantified DA responses to the tone (0–4 s after tone onset, before reward delivery) and to the reward (0–4 s after reward port entry). For the mPFC, we quantified the mean DA signal because responses there were tonic, whereas for the NAcC, where we observed event-locked phasic responses, we quantified the peak DA signal in each window. Interestingly, NAcC DA responses were altered by winning, as shown by significant differences in tone and reward responses alone vs during competition (Supp Fig 5g-h). To further investigate how social competitive behavior altered DA dynamics, we compared winning and losing trials. Both mPFC and NAcC DA signals were larger during the tone and reward windows on winning than on losing trials (Figure 4a-b; Supp 6a-i). This difference in tone responses was consistent with agent RPEs (Figure 4c). In contrast, losses resulted in a pattern of DA signals that was not explained by RPE. Whereas losing agents showed a negative RPE during the reward window, losing mice showed a positive DA response in the NAcC and no response in the mPFC (Figure 4a-c). These results suggest that DA dynamics during the reward period of social competition do not reflect RPE alone and could instead signal ongoing learning, salience, or goal-oriented behavior.

**Figure. 4.**
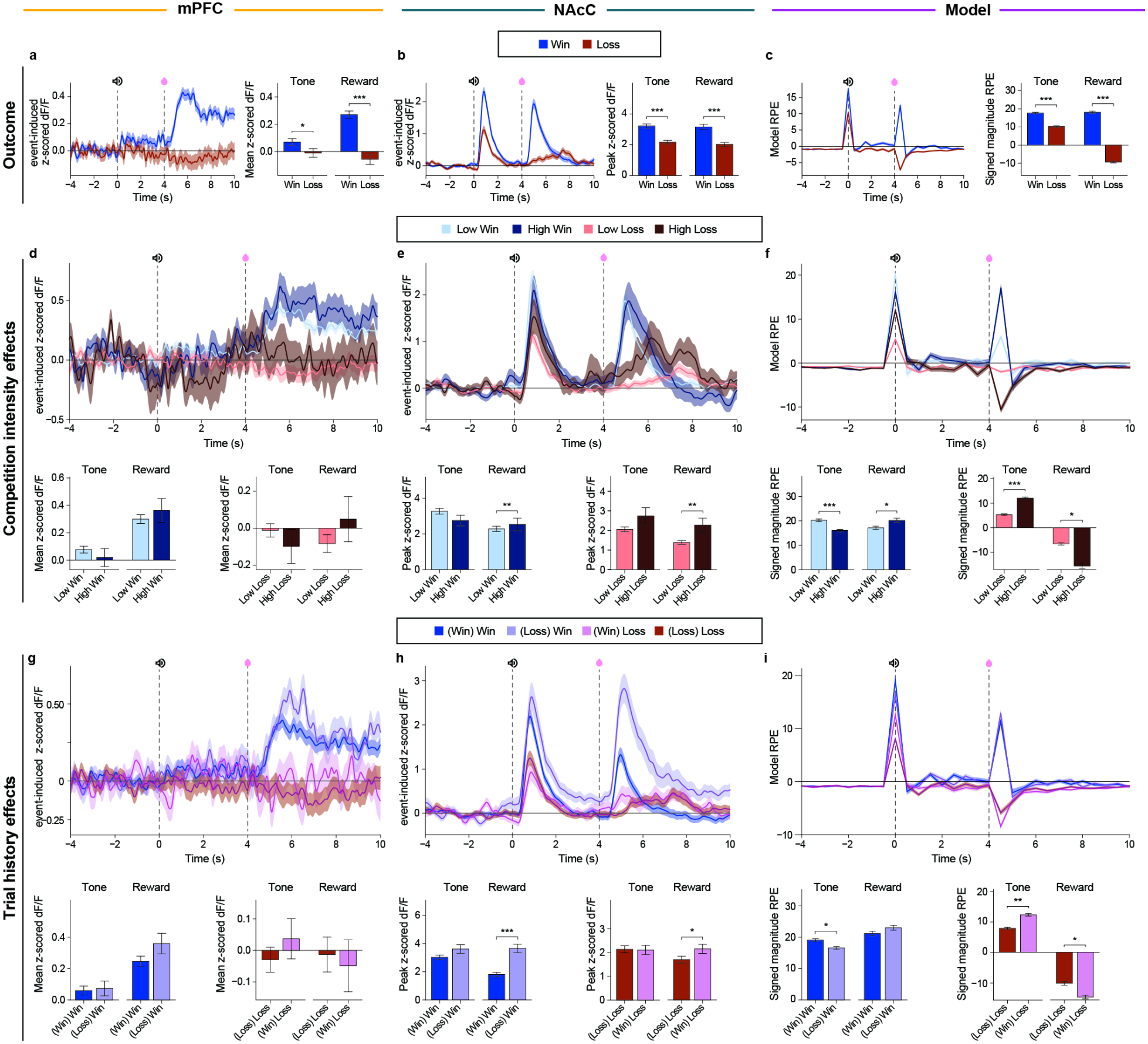
| Outcome, competition and trial history shape dopamine responses and agent reward prediction errors. a, Medial prefrontal cortex (mPFC) responses for wins versus losses (win=365, loss=319 trials): tone, *z* = −2.10, *P* = 0.0360; reward, *z* = −7.40, *P* = 1.37 × 10⁻¹³. **b,** Nucleus accumbens core (NAcC) responses (win=250, loss=198 trials): tone, *z* = −8.33, *P* = 8.28 × 10⁻¹⁷; reward, *z* = −6.84, *P* = 7.84 × 10⁻¹². **c,** Model reward prediction errors (RPEs; 901/901 agent-trials): tone, *z* = −13.87, *P* = 4.53 × 10⁻⁴³; reward, *z* = −42.91, *P* < 10⁻³⁰⁰. **d,** mPFC responses by competition intensity and outcome. **e,** NAc responses; reward peaks differed for low versus high competition after wins (low=183, high=47 trials; *z* = 2.76, *P* = 0.00586) and losses (low=156, high=22 trials; *z* = 3.17, *P* = 0.00305). **f,** Model RPEs; low versus high competition differed after wins (low=481, high=451 agent-trials): tone, *z* = −4.64, *P* = 8.79 × 10⁻⁶; reward, *z* = 2.20, *P* = 0.0312; and losses (low=481, high=451 agent-trials): tone, *z* = 6.07, *P* = 4.38 × 10⁻⁹; reward, *z* = −2.23, *P* = 0.0312. **g,** mPFC responses by current and preceding outcome. **h,** NAcC responses; reward peaks differed for (Win) Win versus (Loss) Win (ww=153, lw=57 trials; *z* = 5.62, *P* = 3.83 × 10⁻⁸) and (Win) Loss versus (Loss) Loss (wl=65, ll=121 trials; *z* = −2.17, *P* = 0.0297). **i,** Model RPEs; tone responses differed for (Win) Win versus (Loss) Win (ww=784, lw=800 agent-trials; *z* = −2.29, *P* = 0.0312) and (Loss) Loss versus (Win) Loss (ll=784, wl=799 agent-trials; *z* = 2.83, *P* = 0.00933); reward responses differed for the latter comparison (*z* = −2.65, *P* = 0.0136). Parentheses indicate preceding outcome. Dashed lines mark tone (0 s) and reward delivery (4 s); traces are aligned to tone onset and reward-window bars to reward port entry. Traces and bars show mean ± s.e.m. across trials. mPFC bars show mean z-scored ΔF/F; NAc bars show peak z-scored ΔF/F; model bars show signed extremum RPE. Data comprise 15 mPFC mice, 10 NAc mice and 20 agents from 10 runs. Statistics are mixed-model Wald *z* tests with mouse or agent random intercepts; all *P* values are false discovery rate adjusted.

**Figure 5:**
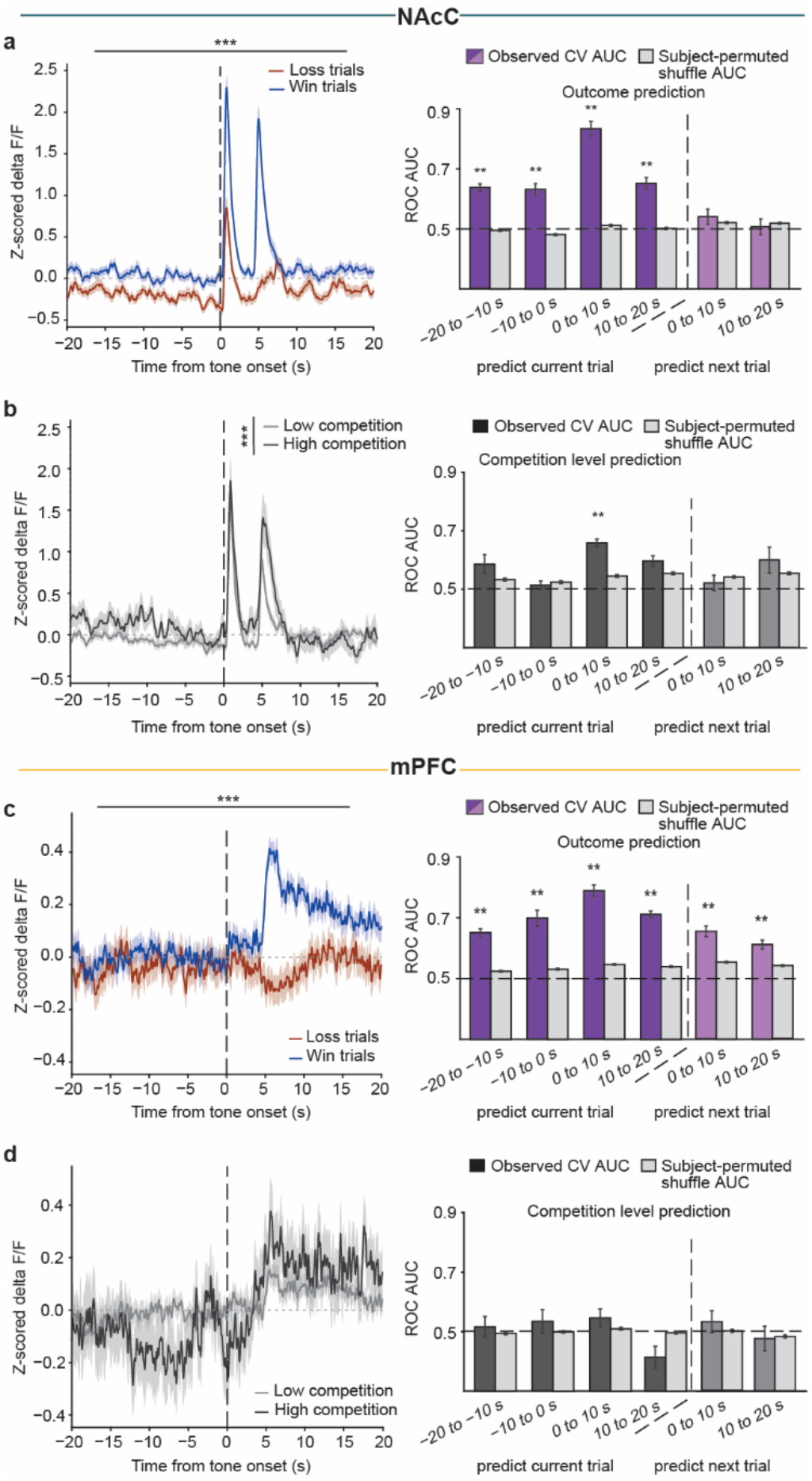
NAcC and mPFC DA predict social competition outcomes at different timescales. a. **a.** Left, mean NAcC DA traces on win and loss trials, aligned to tone onset without pre-tone baseline normalization. NAcC DA response significantly varied with trial outcome and time bin (trial type x time bin interaction: Wald χ²(5) = 40.26, *P* = 1.32 × 10⁻⁷). Right, NAcC DA predicted current trial outcome even before tone onset. Bars show mean ± s.e.m. ROC AUC across five cross-validation folds for support vector machine (SVM) classifiers trained to predict the outcome of the current or next trial from NAcC DA in the indicated time windows. Significance of the classification was assessed by comparing observed AUC with AUCs from 100 within-subject label permutations (current trial prediction: -20 to –10 **p=0.01; -10 to 0 **p=0.01; 0 to 10 **p=0.01; 10 to 20 **p=0.01). Data include 250 win and 205 loss trials from 10 mice. **b.** Left, same as **a.** for average NAcC DA traces during high competition vs low competition trials independent of trial outcome. NAcC DA response significantly varied with competition level (trial type: Wald χ²(5) = 11.11, *P* = 8.59 × 10⁻^4^). Right, same as **a.** for decoding competition level of current or next trial. Only NAcC DA in the 0–10 s window predicted competition level (current trial prediction: 0 to 10 **p=0.01). Data include 69 high and 340 low competition trials from 10 mice. **c.** Left, same as **a.** for average mPFC DA traces. mPFC DA significantly varied with trial outcome and time bin (trial type x time bin interaction: Wald χ²(5) =34.29, *P* = 2.09 × 10⁻^6^). Right, same as **a.** using mPFC DA traces as classifier input. mPFC DA predicted outcomes on both the current and next trial (current trial prediction: -20 to –10 **p=0.01; -10 to 0 **p=0.01; 0 to 10 **p=0.01; 10 to 20 **p=0.01; next trial prediction: 0 to 10 **p=0.01; 10 to 20 **p=0.01). Data include 365 win and 336 loss trials from 15 mice. **d.** Left, same as **b.** for average mPFC DA traces. mPFC DA varied only with time bin (time bin: Wald χ²(5) =15.96, *P* = 0.007). Right, same as **b.** using mPFC DA traces; no window predicted competition level above chance. Data include 63 high competition trials from 12 mice and 560 low competition trials from 15 mice. All plots indicate means with standard error across trials or validation folds. Dashed lines indicate tone onset times.

We next asked how competition intensity affected DA dynamics by comparing low and high competition trials, defined by whether competitive bouts (or, for agents, collisions) occurred during the tone (Methods). mPFC DA did not differ with competition intensity, whereas both NAcC DA and agent RPEs did, on both winning and losing trials (Figure 4d-f). During the tone, RPE and NAcC DA responses resembled each other. During the reward period of winning trials, NAcC DA was higher on high than on low competition trials, as predicted by RPE models. In the model, these competition-related RPE modulations required memory (recurrent connections) and a high collision penalty, suggesting that memory of competitive history is needed to produce them (Supp Fig 6j-l). Contrary to RPE model predictions (Figure 4f), however, losing trials also increased NAcC DA, albeit with a longer latency than on winning trials. This losing response was greater on high vs. low competition trials (Figure 4e). Of note, NAcC DA tone responses did not differ between high-competition wins and losses (paired *t*(8) = 1.52, Holm-adjusted *p* = 0.365; *n* = 9 mice), suggesting that the overall win-loss difference in tone responses reflects differences in task engagement or expectations of winning. These results suggest that NAcC DA signals goal-oriented behavior or salience during the reward period. During inter-trial intervals, initiating and receiving pushes at the reward port had opposite effects on NAcC DA, which increased in the mouse that initiated a push and decreased in the mouse that received it, whereas mPFC DA was unaffected (Supp 7).

We next asked whether the previous trial’s outcome altered tone and reward DA signals and agent RPE. Trial history did not significantly alter mPFC DA (Figure 4g). In the NAcC, it altered reward responses. Wins that followed a loss produced larger DA reward responses than wins that followed a win, and losses that followed a win produced smaller responses than losses that followed a loss (Figure 4h). In contrast, trial history modulated agent RPEs mainly during the tone (Figure 4i). Because the prior trial’s outcome affected DA on the next trial, we used support vector machine (SVM) classifiers to test whether DA in different time windows predicted competitive outcome and intensity on the current and next trial (Supp 8). NAcC DA differed between wins and losses even in the baseline period before tone onset (linear mixed-effects model, win-loss: β=0.248, 95% CI [0.169,0.327], z=6.15, p=7.48x10^-10^) and predicted current trial outcome as early as 20 seconds before the tone onset (Figure 5a). However, NAcC DA on the current trial did not predict the outcome of the next trial. NAcC DA predicted competition intensity (high vs. low) only in the 0–10 s window after tone onset (Figure 5b). In contrast, mPFC DA predicted both current and next trial outcomes but not competition intensity (Figure 5c-d). Overall, these results show that mPFC DA and NAcC DA track competitive outcomes on different timescales.

## Discussion

Here, we characterized DA dynamics in the mPFC and NAcC across a spectrum of social contexts, from passive interactions to active competition for reward. We demonstrate that while both regions signal social novelty, they do so through distinct modes and may serve dissociable functions. NAcC DA exhibited phasic responses to social investigation, tracked social motivation, and displayed a U-shaped representation of social familiarity.

In contrast, mPFC DA showed elevations on longer timescales that were selective for socially significant agents, consistent with recently described roles in salience encoding role rather than motivational drive^25,26^. During social competition, NAcC DA tracked agent RPEs on winning trials but diverged from them on losing trials, especially high-competition losses, suggesting that it serves a learning and salience role beyond simple value updating. mPFC DA predicted both current and next trial outcomes, consistent with a role in longer-timescale competition tracking. Together, these findings reveal a division of labor between mesolimbic and mesocortical dopamine in encoding social information, with NAcC DA reflecting moment-to-moment salience, motivation, and learning signals and mPFC DA providing temporally extended social salience and competitive signals.

Our habituation-dishabituation experiment replicated recent NAcC DA recordings showing social novelty signaling^7^. However, our finding that interactions with cagemates also evoke high NAcC DA suggests that NAcC DA does not simply encode familiarity. One possibility is that NAcC DA encodes social context novelty, such that seeing an animal in one context for the first time is salient. While Dai et al., demonstrated that NAcC DA is necessary for novelty recognition, additional experiments are needed to determine if NAcC DA is also required for cagemate recognition. To our knowledge, this study provides the first recordings of mPFC DA with high temporal resolution during social interactions. During passive interactions, mPFC DA signals were tonic rather than time-locked to investigation onset. mPFC DA was highest with the first novel mouse presented and with cagemates, suggesting a salience signal for the social context.

To test whether DA signals during social competition were consistent with RPEs, we designed a MARL model in which two artificial agents learned to compete for a cued reward using the other agent’s behavior as feedback to guide their next action. This platform can be used for simulating contexts and behavioral scenarios to test and refine hypotheses prior to experimentation. Agents in the model behaved similarly to mice, forming winner-loser relationships and colliding mostly around the time of reward delivery. In addition, agent RPEs during the outcome period increased phasically on winning trials and decreased on losing trials. In mice, NAcC DA reward responses on winning trials largely matched agent RPEs, whereas on losing trials NAcC DA increased rather than showing the negative RPE of losing agents.

Competition intensity modulated both NAcC DA signals and agent RPE, but not mPFC DA signals. Tone responses during high competition win and loss trials did not differ, suggesting that the differences observed in tone responses during all win vs loss trials (Fig. 4) are driven by loser mice or agents having an expectation of losing on low-competition losses. NAcC DA signal increases during the outcome of losing trials were more prominent in high competition trials in which the loser mice engaged in competitive bouts during the tone. Interestingly, the larger NAc DA signals corresponding to high competition loss trials could be related to the “near-miss” effect in gambling, in which almost winning (particularly when associated with cues similar to those of a win) can promote future gambling^27^. This phenomenon is evident in rats and modulated by dopamine receptor activity^28^. NAcC DA responses during losses may therefore help keep the mouse motivated to compete on the next trial. However, our supervised classifier results show that NAcC DA in one trial does not predict the next trial outcome, making a distinction between motivation state and likelihood of winning.

An alternative non-exclusive hypothesis that may explain our results is that NAc DA during losses provides a salience signal. Our results are consistent with a recent study showing that in negative reinforcement tasks, omitting an expected shock did not decrease NAcC DA^29^. Kutlu et al., showed that NAcC DA increased with stimulus intensity, irrespective of stimulus valence^29^. These authors also showed that the increase in NAcC DA signal in response to an aversive outcome was largest when its probability was most uncertain, which has been shown using microdialysis as well^30^. In our task, losing may be more salient on high vs. low competition trials, resulting in a larger NAcC DA response. Social competition is an ethologically relevant source of reward uncertainty because it involves a competitor. Trials with high competition have a lower probability of obtaining reward, which might drive the observed increases in NAcC DA reward responses. Of note, larger reward responses on high-competition wins were also observed in the RPE signals of the simulated agents, consistent with a reinforcement learning account. NAcC DA also predicted trial outcome up to 20 s before tone onset. Future studies that inhibit DA release in the NAcC during losses will clarify the role(s) of these increases in DA signals in maintaining the motivation and engagement required for social competition. Alternatively, observing the competitor obtain a reward may evoke a vicarious increase in NAcC DA that is unrelated to motivation. This possibility is consistent with human research showing that the ventral striatum responds when another person receives a reward^31^. A vicarious reward signal could explain why NAcC DA still increases after reward delivery on losing trials, although the longer peak latency on losing trials points to a closer link with goal-oriented and motivated behavior.

While NAcC DA showed rapid, phasic responses during competitive behavior, mPFC DA did not. During the reward competition task, mPFC DA responses were sustained and slow. These slower dynamics are consistent with previous work in non-social contexts showing slow changes in DA signals in mPFC following salient events^25,26^. Interestingly, a recent study showed that DA recruits mPFC astrocytes during a territorial dominance assay (the tube test)^21^. This study used conditioned context preference to measure preference for the winning context where the tube test occurred as a metric of a “winning memory”, and showed that DA acts on astrocytes in mPFC to promote winning memories and facilitate winning when encountering strangers in subsequent tube tests^21^. It is therefore possible that some of the DA we measured during wins acts on astrocytes. However, Noh et al. showed that astrocytic DA signaling is highest when competing with strangers, whereas we used cagemates with established hierarchies. In our task, mPFC DA predicted both current and next trial outcomes, suggesting prospective coding or tracking of competitive dynamics across trials. This is consistent with a previous study showing that in a non-social risky decision-making task, mPFC DA levels reflected overall reward rates for the session, possibly to guide choice^27^. Importantly, DA signals in both mPFC and NAcC during homecage interactions were not correlated to social rank, suggesting it is not acting as a dominance signal despite previous reports on NAc DA concentration and social rank^10^. However, our findings during social competition suggest that mPFC DA signals may encode real-time dynamic ranking that emerges during the session, rather than static social ranks.

Overall, our findings show that DA in both the mPFC and NAcC tracks social competition, but on different timescales. NAcC DA signals tracked real-time reward and social motivation, while mPFC DA signals tracked salience and longer-term competition outcomes. While prior work has established distinct roles for mPFC and NAc DA in non-social contexts, such as risk-based decision making^27^, whether these functional distinctions extend to social competitive contexts was unknown. Our data suggest that the dissociation between mesocortical DA, which carries tonic, contextual signals, and mesolimbic DA, which carries phasic learning and motivational signals, extends to the social domain.

## Methods

### Animals

All experimental protocols were approved by the University of Florida Institutional Animal Care and Use Committee (IACUC). Male C57BL/6 mice (n = 32) were obtained from The Jackson Laboratory at 8 weeks of age and housed in groups of four. Mice were maintained on a 12 h reverse light cycle (8:30 A.M. to 8:30 P.M.), with all behavioral experiments conducted during the dark phase between 9:00 A.M. and 6:00 P.M. Food and water were available *ad libitum*, except during reward training and reward competition, when mice were food restricted to max 85% of their baseline body weight. All mice were handled for three days prior to behavioral testing and identified using unique tail markings applied with a permanent marker, which were reapplied as needed.

### Stereotaxic Surgeries

All surgeries were conducted on mice at least 8 weeks of age under aseptic conditions and body temperature was maintained with a heating pad. Animals were anesthetized throughout surgical procedures using isoflurane (5% for induction, 1-2% for maintenance) and ophthalmic ointment was applied to both eyes to prevent corneal desiccation. A midline incision was made down the scalp and a craniotomy was performed above the injection site using a hand drill mounted to a stereotaxic arm. Unilateral (right hemisphere) 250nl injections of dLight1.3b [AAV5-hSyn-dLight1.3b] (Addgene) were stereotaxically targeted to the mPFC (AP: +1.8, ML: +1.0, DV: -2.4, mm from bregma) or the NAcCcore (Either AP: +1.0, ML: +1.1, DV: -4.5 or AP: +1.0, ML: +1.1, DV: -4.75, mm from bregma).

Virus was delivered at a rate of 10 nL per second. After 250nL were dispensed, the injection needle was left in place for at least 10 minutes. The needle was then slowly and fully retracted from the craniotomy. A chronic optical fiber cannula consisting of a borosilicate fiber (400 µm core diameter, 0.66 numerical aperture, flat tip; Doric Lenses) housed in a 2.5 mm diameter metal ferrule was implanted 0.2 mm above the injection site. Fiber lengths of 2.5 mm and 5.0 mm were used for the mPFC and NAc, respectively. The cannula secured to the skull using a thin layer of adhesive cement (C&B Metabond; Parkell), followed by cranioplastic cement (Ortho-Jet; Lang) mixed with black carbon powder. At the end of surgery, animals were placed in an empty cage with a heating pad underneath until fully responsive. Mice were left to recover from the surgery for at least 1 month to obtain satisfactory viral expression.

### Fiber Photometry

Fiber photometry recordings were conducted using the RZ10x Lux Integrated Processor (Tucker Davis Technologies, TDT). Excitation light was generated using integrated Lux LEDs at 465 nm (Lx465) for dopamine sensitive dLight1.3b fluorescence and 405 nm (Lx405) as an isosbestic control. Excitation wavelengths were combined through a Lux Optical Manifold (TDT), which uses a series of dichroic mirrors and bandpass filters to direct excitation light to the implanted optical fiber via a fiber optic patch cord. Emitted fluorescence was collected through the same optical fiber, separated from excitation light by the optical manifold, and detected using an integrated Lux photosensor (LxPS1, TDT). Excitation light power was maintained between 45 and 55 µW for NAcCrecordings and between 70 and 75 µW for mPFC recordings. Data acquisition, LED modulation, and signal demodulation were controlled using TDT Synapse software.

### Fiber Photometry Analysis

All fiber photometry data were analyzed using custom Python code (GitHub: https://github.com/padillacoreanolab/Fiber_Photometry). Raw DA and isosbestic (ISOS) signals were extracted from TDT blocks using the TDT Python API. Both channels were then anti-aliased and downsampled to 100 Hz with polyphase resampling (scipy.signal.resample_poly). We removed the first 30 s of each trial to eliminate initial LED artifacts and truncated the final 10 s to avoid recording periods when the mouse was alone and experimenter interaction (e.g., reaching into the box) could introduce artifacts. We then applied a 2^nd^-order Butterworth low-pass at 3 Hz (zero-phase via filtfilt) to suppress high-frequency noise. Slow baseline drift was modeled per channel by fitting a double-exponential baseline, with bounded least squares (curve_fit). We subtracted the fitted baselined and recentered each trace by adding back its original mean, thereby removing drift without altering DC level. To deal with motion artifacts, we fit a robust linear model of DA on ISOS using iteratively reweighted least squares with a Tukey bisquare M-estimator (Keevers and Jean-Richard-dit-Bressel, 2025). Then ΔF/F was computed as (DA – ISOS / ISOS).

Two z-score normalization methods were used: standard and event-induced. Standard z-scoring used the mean and standard deviation of the entire recording session. Event-induced z-scoring further normalized ΔF/F relative to the 4 seconds preceding event onset, allowing detection of transient responses. Peri-event windows typically spanned 10 seconds post-onset and were averaged per mouse prior to group comparisons. Social behaviors were manually annotated using BORIS and aligned to photometry traces using synchronized video timestamps. Timestamps for tone and reward events were extracted directly from Med PC operant chamber code (Med Associates Inc.). Dopamine metrics included peak (maximum value within the event window) and Mean z-scored ΔF/F. For the habituation-dishabituation task and home-cage free interaction task, mean z-scored ΔF/F was calculated from investigation onset to its annotated offset. For investigations shorter than 1 s, the averaging window was extended to the first local maximum in the dopamine signal after investigation offset. This allowed responses to brief investigations to be captured when the dopamine signal peaked after the behavior ended. Across the habituation-dishabituation task and home cage analyses, 503 of 1,699 annotated events (29.6%) met the extension criterion. The median extension beyond behavior offset was 0.247 s, and the longest was 1.47 s. The longest total averaging window among these events was 2.37 s from investigation onset.

### Exclusion Criteria

Animals were excluded from all analyses if histological verification revealed incorrect targeting of the intended brain region (NAc: n = 5; mPFC: n = 1). Additional exclusions were made on an experiment specific basis due to behavioral abnormalities or poor photometry signal quality. One NAcC mouse was excluded from the habituation and dishabituation assay due to atypical behavioral responses. One NAcC mouse was excluded from the reward competition and social defeat assays due to loss of fluorescence signal. Additionally, one recording session from an mPFC mouse was excluded from the reward competition analysis due to repeated disconnections of the optical fiber patch cord. All remaining recordings from these animals were retained for analysis where applicable.

### Behavioral Assays

For all experiments, a fiber optic patch cord was connected to the implanted optical fiber, and the subject mouse was allowed to habituate to the tether in isolation for at least 5 min. Following habituation, a 3 min baseline was recorded prior to the onset of each behavioral task to account for initial LED artifacts and establish a baseline fluorescence signal.

For all behavioral assays conducted in the home cage (habituation and dishabituation and home cage free interaction tasks), cage mates and environmental enrichment were removed, and a custom 3D printed wall extender was placed on top of the cage to prevent the subject from looking outside or escaping during the experiment. Social investigation was manually annotated and defined as active exploration of the intruder involving close nasal contact with any part of its body, including sniffing and whisker contact.

## HABITUATION DISHABITUATION TASK

The habituation and dishabituation task was conducted to assess behavioral and dopaminergic responses to repeated social encounters and social novelty. After attaching a patch cord to the implanted fiber of the subject mouse, the mouse habituated to the tether for at least 5 minutes prior to acquiring a baseline recording. Following the baseline recording, a novel male conspecific was introduced into the subject’s home cage for 2 min and subsequently removed for 1 min. The same conspecific was presented for a total of five exposures to assess social habituation. During the sixth trial, a different novel male conspecific was introduced for 2 min to assess dishabituation. Recording continued for an additional minute following removal of the final intruder.

Total investigation time was quantified for each exposure to assess behavioral habituation and dishabituation. Dopamine responses were quantified as the mean z scored ΔF/F during the first investigation bout of each exposure and across all investigation bouts. To examine dopamine dynamics across successive investigations, mean dopamine responses were quantified separately for each of the first five investigation bouts within an exposure. Additionally, Pearson correlation analysis was performed between total investigation time and mean dopamine responses to assess the relationship between dopaminergic signaling and social investigation.

## HOME CAGE FREE INTERACTION TASK

The home cage free interaction task was conducted to assess behavioral and dopaminergic responses to social agents of varying familiarity. Following the baseline recording, a novel male conspecific was introduced into the subject’s home cage for 10 min to establish short term familiarity (acquisition phase). Following a 1 min intertrial interval, three male conspecifics of differing familiarity levels were individually introduced in a randomized order for 5 min each: a novel conspecific with no prior interaction, a short term familiar conspecific previously encountered during the acquisition phase, and a long term familiar conspecific (cagemate). Mice serving as familiar social agents were not recorded as subjects on the same day, and vice versa.

Total investigation time was quantified for each social agent to assess behavioral differences across familiarity levels. Dopamine responses were quantified as the mean z scored ΔF/F during the first investigation bout and across all investigation bouts for each social agent. To examine how dopamine responses evolved with repeated investigations, mean dopamine responses were quantified separately for each of the first five investigation bouts. Additionally, Pearson correlation analysis was performed between the dopamine response during the first investigation bout and total investigation time to assess the relationship between initial dopaminergic responses and subsequent social engagement.

## REWARD TRAINING AND COMPETITION

Mice underwent 10 days of reward training before reward competition. During training, mice were individually placed in Med PC operant chambers (Med Associates Inc.) equipped with custom 3D printed reward ports. A custom rotating tether system prevented entanglement during subsequent competition sessions. A 10 s auditory tone (70 dB), presented at pseudorandom intervals, served as a reward predictive cue. A 15 µL reward of vanilla Ensure® was delivered 4 s after tone onset. Infrared beam breaks detected port entries. Latency to port entry and the probability of port entry following tone onset were measured across training to assess acquisition of the cue–reward association. Cage mates were trained simultaneously, rotated among chambers daily, and received 1 h training sessions.

Once all mice achieved a mean port entry latency of 10 s or less after tone onset, they underwent reward competition over four consecutive days. Each mouse participated in 4 sessions, including two sessions were it was recorded. Each 31 min session contained 19 trials separated by variable intertrial intervals. Training and competition sessions were recorded at 30 frames/s. Competition trials were manually scored as wins, losses, or ties. Social rank was calculated from competitive outcomes relative to cage mates using David’s score. Ties were excluded from dopamine analyses but retained as contested trials in behavioral analyses.

Dopamine dynamics were visualized with peri event time histograms aligned to tone onset. Tone responses were quantified over 0–4 s after tone onset, and port entry responses over 0–4 s after port entry. For each trial, peak z-scored ΔF/F was used in the NAc, where responses were transient and peak amplitude could also be compared with the computational model. Mean z-scored ΔF/F was used in the mPFC, where responses were less sharply peaked and a maximum would be more sensitive to isolated noise. Trial values were averaged within each subject before group comparisons. Trials were grouped by outcome (win or loss) and by competition intensity (high or low). To assess trial history, each trial was also classified by its outcome and that of the immediately preceding trial: win following win, win following loss, loss following win, or loss following loss. High competition trials were defined as trials in which both mice actively competed for the reward at the reward port for the majority of the trial time (>5 seconds). Low competition trials were defined as trials in which only one or no mice attempted to retrieve the reward during the trial time.

### Multiagent Reinforcement Learning model

#### Environment

The competition experiment is simulated virtually with a multi-agent, velocity-based environment (adapted from <u>simple_push pettingzoo env</u>). The two virtual “mice” are placed in a constrained 2-D box where their discrete actions (a_t_) affect their own velocity at the next time step (v_t+1_). Each action represents the effect of a constant amount of acceleration in one of five directions – up, down, left, right, no change.

A landmark on the left wall represents the reward port. At any given timepoint, both virtual “mice” receive an observation of the environment that consists of their position, their velocity, their relative distance to the reward port, their relative distance to the other agent, and if the reward cue at the reward port is “on” or not. Similar to the experiments, reward is only made available to the virtual “mice” 8 timesteps (in the experiments 4 seconds) after the reward cue turns on (this information is not part of the virtual “mice’s” observation function but must be learned through experience). Whichever virtual “mouse” arrives first at the reward port when reward is available will receive the reward for that trial (+50). If neither mouse makes it to the reward port within 50 timesteps of the reward cue turning on, the trial ends and the reward cue is reset.

#### Collisions

Both virtual “mice” have equal mass and in the case of collisions, will slightly repel each other in opposite directions (see physics from pettingzoo env). There is a negative penalty associated with collisions that is given to both agents (-3, -6, -9 depending on if the collision penalty is low, medium, or high).

Other parameters for the environment are detailed in the table below:

| **Parameter** | **Value** |
|---|---|
| Reward for reaching port first | +50 |
| Penalty for collisions | -3, -6, or -9 |
| Radius of agent | 0.15 |
| Radius of reward port | 0.15 |
| Dimensions of environment | 2 x 2 |
| Intertrial period | ~*U*(50 time steps, 120 time steps) |
| Time between reward cue and reward available | 8 time steps |
| Time before trial resets if neither agent has taken reward | 50 time steps |

#### Model

Each virtual “mouse” is a deep reinforcement learning agent that is trained with an off-policy actor-critic algorithm. The goal of each virtual “mouse” is to maximize the amount of reward per episode:

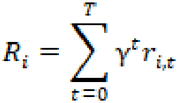

To learn a behavioral policy that maximizes reward per trial, the virtual “mice” learn parameters for their policy function that maximize the below objective function:

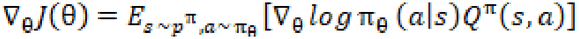

Neural networks are used to learn the policy (“actor”) and value (“critic”) functions for each “mouse” and are trained off-policy with independent replay buffers for each “mouse”. For each training update to the actor and critic networks, a random sample of past examples was taken from the replay buffer. Target actor and critic networks were used to stabilize training, for each sample, actions at the next timestep were recalculated with the target actor network:

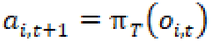

The actor and critic loss were calculated based on these samples from the replay buffer with the below equations respectively:

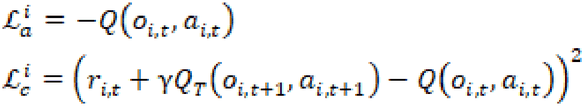

Where the subscript *T* denotes the target network. The actor and critic networks were updated with respect to the gradients of the above loss functions and the parameters of the target actor and critic networks were updated more slowly with the below equation:

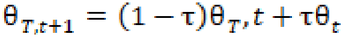

Initially, feedforward neural networks governed by the below equation were used to approximate each agent’s policy and value function:

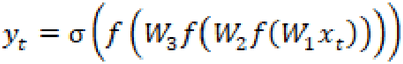

Where σ is a tanh function and f is a RELU function.

To compare these “mice” with feedforward neural networks to “mice” with “memory” (or recurrent weights) while keeping the number of parameters and non-linearities the same, we trained additional “mice” with recurrent neural networks using the below equations:

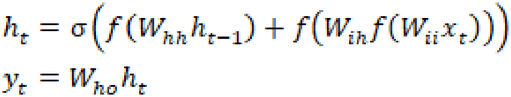

Other hyperparameters for training are detailed in the table below:

| **Parameter** | **Value** |
|---|---|
| Dimension of weight matrices | 64 |
| Training steps | 2,000,000 |
| Actor learning rate | 0.001 |
| Critic learning rate | 0.001 |
| Epsilon (probability of sampling random action during training) | 0.1 |
| Noise rate (weighting of gaussian noise added to output action vector during training) | 0.1 |
| Gamma (future discounting of reward) | 0.95 |
| Tau (rate at which the target networks are updated) | 0.01 |
| Replay buffer size | 50,0000 |
| Batch size for each training update | 256 |

#### Reward Prediction Error

When graphed, reward prediction error is calculated with the below equation:

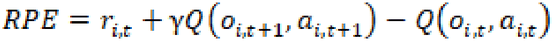

#### Classification models

Dopamine activity was used to classify current- and next-trial outcomes (win/loss) and competition levels (high/low). Classifiers were trained using 10 features of tone-aligned, z-scored dopamine traces containing 1-bins averaged data. The classification was done separately for four trial windows surrounding tone onset (−20 to −10, −10 to 0, 0 to 10, and 10 to 20 s). Each classifier consisted of class-balanced support vector machines with radial basis function kernels. Hyperparameters were optimized for each model, and performance was evaluated using a 5-fold cross-validation process. The mean and standard error of the 5-folds is reported in Figure 5. Feature standardization was fitted within each training fold. Hyperparameters were selected by inner-fold ROC AUC over C ∈ {0.1, 1, 10} and γ ∈ {scale, 0.01, 0.1}. Performance was quantified using pooled out-of-fold ROC AUC.

Significance of the model performance was assessed using 100 label permutations. Labels were shuffled across trials within each subject, thus preserving subject-specific class counts. For each permutation, preprocessing and classifiers were refitted using the original outer-fold partitions and fold-specific hyperparameters selected from the observed data; hyperparameter tuning was not repeated. One-sided permutation p-values were calculated as (1 + number of null scores ≥ observed score)/(1 + number of valid permutations) for ROC AUC for a minimum p value of 0.0099. Mean and standard deviation of permutation performance is reported in Figure 5.

### Statistics

All statistical analyses were conducted using custom Python code. Within-subject comparisons were assessed using paired t-tests, with each mouse contributing a paired observation. These included comparisons of dopamine responses across novelty, familiarity, reward outcome, and context conditions.

For the habituation–dishabituation figures, paired t-tests compared the first and second presentations in session 1 and the fifth presentation in session 1 with the first presentation in session 2. These comparisons were performed separately for dopamine responses during the first investigation, dopamine responses across all investigations, and total investigation time in each recorded region.

For the home cage summary figures, paired t-tests compared short-term, long-term, and novel context presentations with the reference short-term presentation. Additional paired t-tests compared baseline with context dopamine activity and pre-investigation with investigation activity. In supplementary analyses of first investigations, eligible events were averaged within mouse before comparing pre-bout and during-bout activity. Duration-matched and fixed 2-s windows were analyzed separately. Relationships between dopamine activity and investigation duration or David’s score were assessed using linear regression; correlation coefficients and *p* values were reported.

Trial-level dopamine responses during reward competition were analyzed using linear mixed-effects models implemented in Python with statsmodels. For each trial, the z-scored fluorescence signal was averaged within six consecutive 5-s bins spanning −15 to +15 s relative to tone onset, without additional pre-tone baseline subtraction or normalization. Separate models compared wins versus losses and high versus low competition. Each model included trial type, time bin, and their interaction as categorical fixed effects, with random intercepts for mouse and session nested within mouse. Models were fitted by maximum likelihood, and fixed effects were evaluated using Wald χ² tests.

Other figure analyses used Welch’s unpaired t-tests or Wilcoxon rank-sum tests for independent observations, two-sided binomial tests for proportions of positive loss responses, and Friedman tests followed by paired Wilcoxon signed-rank tests for syllable-related comparisons. Multiple-comparison adjustments were applied where specified in the figure analyses, including Holm correction and the Benjamini–Hochberg false discovery rate procedure.

Statistical significance was set at *p* < 0.05. Significance markers indicate *p* < 0.05 (*), p < 0.01 (), and p < 0.001 (*). Data are reported as mean ± SEM unless otherwise indicated.

### Histology

Mice were anesthetized with pentobarbital (31.5 mg/ml) and perfused transcardially with 0.9% sodium chloride solution followed by 4% paraformaldehyde (PFA) in 1× phosphate-buffered saline (PBS). Decapitated heads were stored in 4% PFA for 3-5 days and then fibers were removed and brains were extracted and transferred into a 30% sucrose solution in 1× PBS for at least 24 hours. Brains were sectioned at 40 μm thickness using a microtome, and sections were stored at 4°C in 0.05% sodium azide PBS. Mice that did not have fibers directly above the mPFC or NAcC were excluded from the analysis.

### Immunohistochemistry

Brain sections for mPFC and NAcC were incubated for one hour in a blocking solution containing PBS with 3% normal donkey serum (NDS) and 0.2% Triton-X100. Sections were then incubated overnight at 4°C in Rabbit monoclonal recombinant IgG (Synaptic Systems; dilution of 1:5000 in PBS-T with 3% NDS) for GFP expression. The following day, sections were incubated for two hours at room temperature in Goat anti-Rabbit IgG (H+L) Cross-Adsorbed Secondary Antibody conjugated with Alexa Fluor™ 555 (ThermoFisher; dilution of 1:500 in PBS-T with 3% NDS). Stained sections were mounted with Fluoromount-G with DAPI (ThermoFisher).

