## Supplementary figures for "Distinct encoding of social competition by nucleus accumbens and prefrontal cortical dopamine signals"

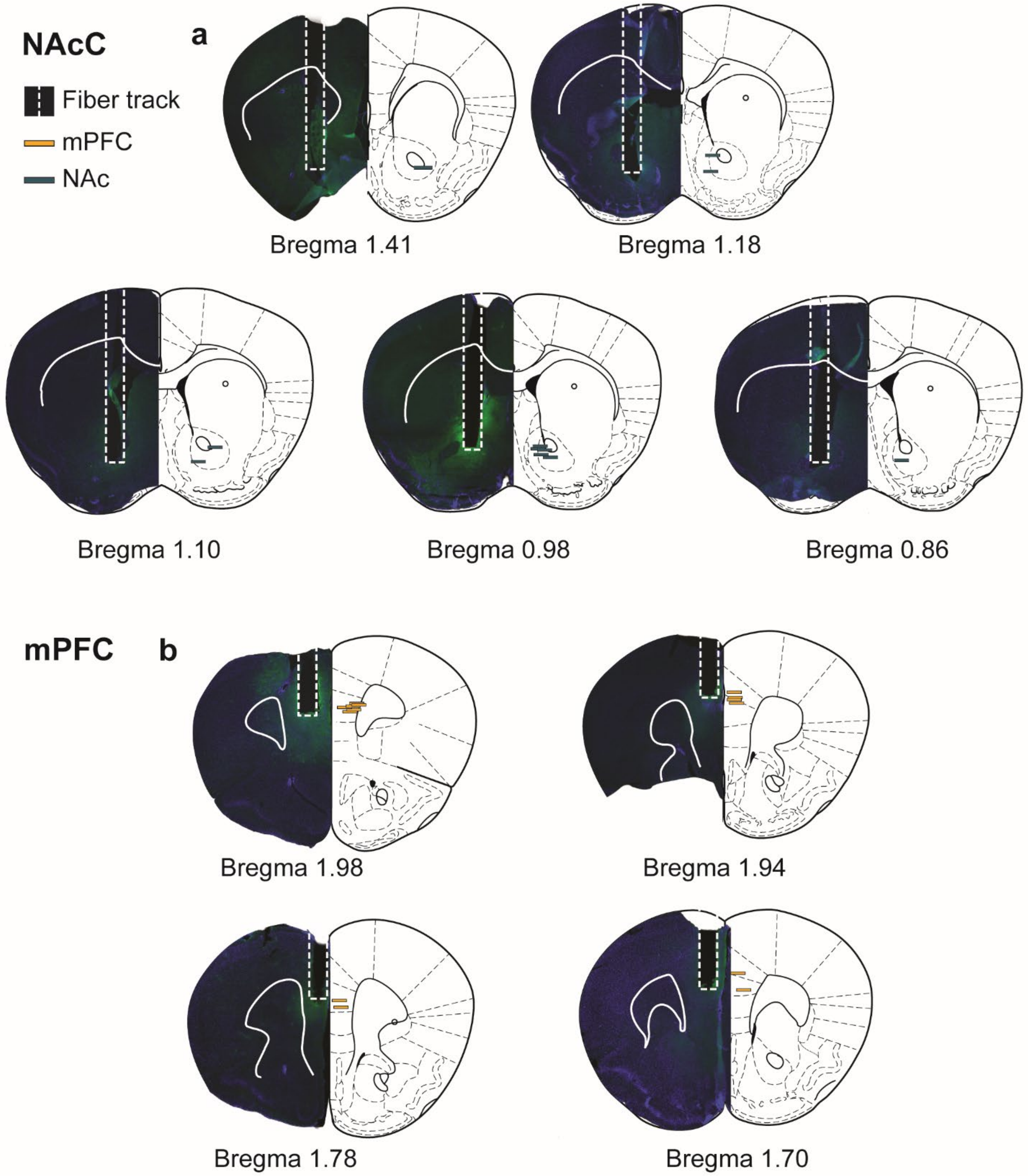



**Supplement 1 | Histological confirmation of optical fiber and dLight1.3b sensor placement in the nucleus accumbens and medial prefrontal cortex**

**a.** Approximate implant locations for optic fibers for one example animal (left hemisphere) and all animals (right hemisphere). Left hemisphere, example histology images of dLight1.3b fluorescence in green, overlayed with mouse brain atlas anatomical features (solid white lines) and approximate fiber track (dashed white lines) for nucleus accumbens mouse subjects. **b.** Approximate implant locations for optic fibers for one example animal (left hemisphere) and all animals (right hemisphere). Left hemisphere, example histology images of dLight1.3b fluorescence in green, overlayed with mouse Paxinos and Watson brain atlas and approximate fiber track (dashed white lines) for medial prefrontal cortex mouse subjects.

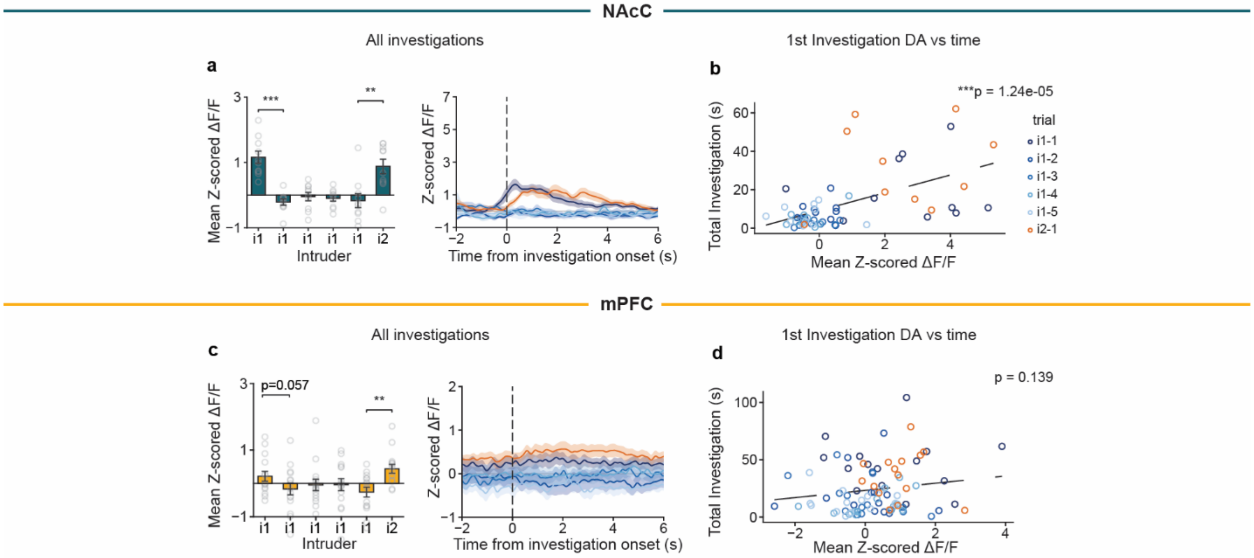


**Supplementary Fig. 2 | Dopamine responses across social habituation and dishabituation.** **a,** Mean nucleus accumbens (NAc) dopamine response across all investigations during each presentation (left) and peri-event time histograms aligned to investigation onset (right). Responses decreased from i1–1 to i1–2 ($n = 10$ mice; $t(9) = 5.988$, adjusted $P = 0.000411$) and increased from i1–5 to i2–1 ($t(9) = -4.236$, adjusted $P = 0.00219$). **b,** Mean dopamine response during the first investigation plotted against total investigation duration for each presentation in NAc mice (59 mouse–presentation observations from 10 mice; Pearson $r = 0.535$, $P = 1.24 \times 10^{-5}$). **c,** Medial prefrontal cortex (mPFC) responses displayed as in **a**. Responses did not differ between i1–1 and i1–2 ($n = 15$ mice; $t(14) = 2.074$, adjusted $P = 0.0570$) but increased from i1–5 to i2–1 ($t(14) = -4.182$, adjusted $P = 0.00185$). **d,** Relationship displayed as in **b** for mPFC mice (87 mouse–presentation observations from 15 mice; Pearson $r = 0.160$, $P = 0.139$). Bars and traces show mean ± s.e.m. across mice; points in **a** and **c** represent individual mice. The dashed vertical lines in **a** and **c** mark investigation onset; dashed lines in **b** and **d** are linear fits. Bar comparisons used paired, two-sided $t$ tests with Holm adjustment. Correlation $P$ values are unadjusted.

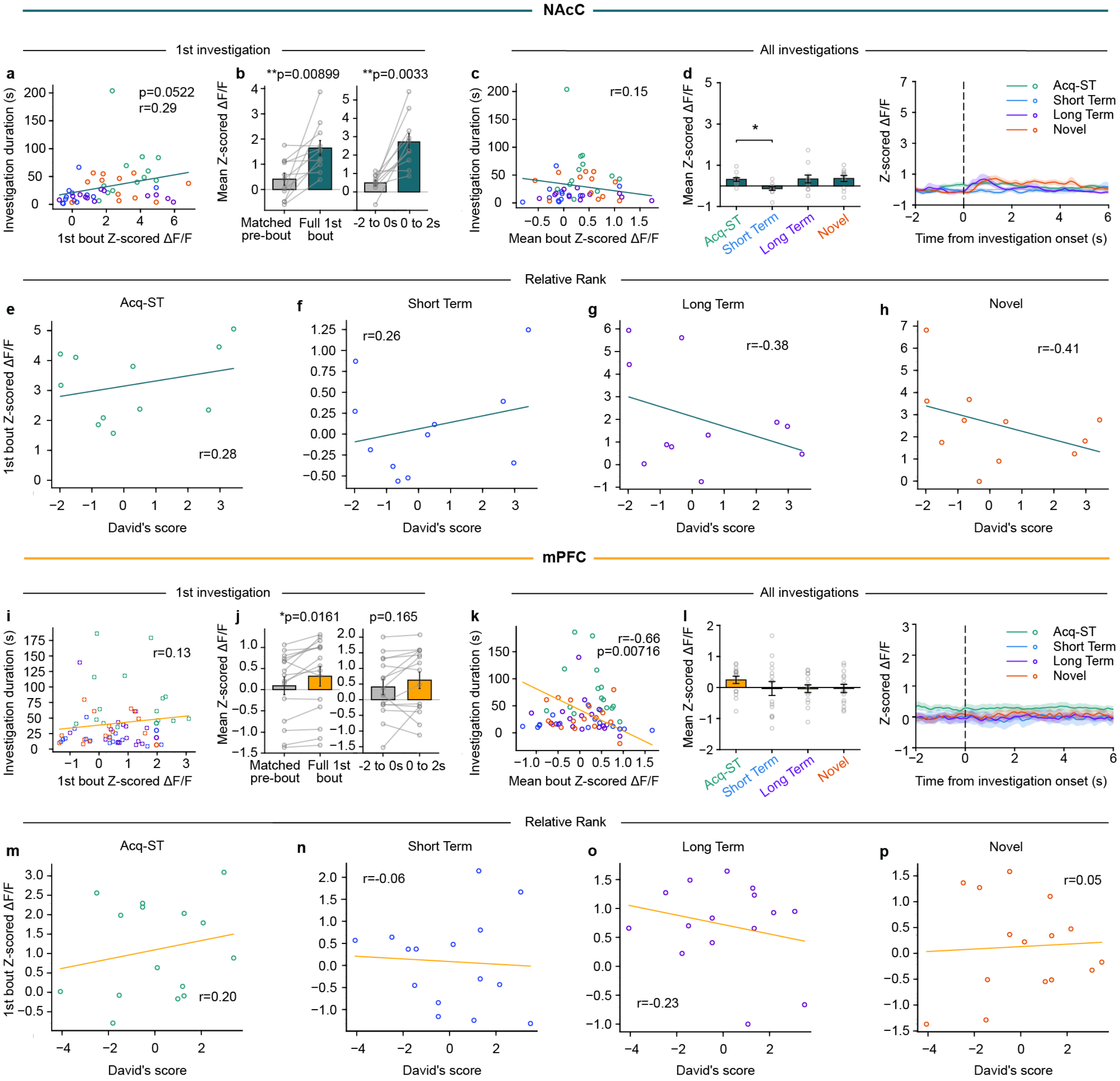


### Supplement 3 | Dopamine dynamics during home cage social investigation

**a–h.** NAc ($n$ = 11 mice). **a.** First bout mean z scored ΔF/F was not correlated with total investigation duration (Pearson $r$ = 0.29, $P$ = 0.0522; 44 mouse–presentation observations). **b.** Responses increased from the duration matched pre bout period to the full first investigation ($P$ = 0.00899; 11 mice), and from −2–0 s to 0–2 s after onset ($P$ = 0.00330; 10 mice). **c.** Across all investigations, mean response did not correlate with duration ($r$ = −0.15, $P$ = 0.658; 11 mouse means). **d.** First bout responses and onset aligned traces by presentation. Short Term responses were lower than Acq-ST ($P = 4.82 \times 10^{-6}$). **e–h.** Responses versus David’s score: Acq-ST ($r$ = 0.28, $P$ = 0.400), Short Term ($r$ = 0.26, $P$ = 0.434), Long Term ($r$ = −0.38, $P$ = 0.251), or Novel ($r$ = −0.41, $P$ = 0.207). **i–p.** mPFC ($n$ = 15 mice). **i.** First bout response did not correlate with total duration ($r$ = 0.13, $P$ = 0.320; 60 mouse–presentation observations). **j.** Responses increased from the duration matched pre bout period to the full first investigation ($P$ = 0.0161), but not from

$-2$–0 s to 0–2 s after onset ($P = 0.165$). **k.** Across all investigations, higher mean responses correlated with shorter duration ($r = -0.66$, $P = 0.00716$; 15 mouse means). **l.** First bout responses and onset aligned traces by presentation. Relative to Acq-ST, responses differed for Short Term ($P = 0.0426$) and Novel ($P = 0.0372$), but not Long Term ($P = 0.219$). **m–p.** Responses were not correlated with David’s score for Acq-ST ($r = 0.20$, $P = 0.467$), Short Term ($r = -0.06$, $P = 0.829$), Long Term ($r = -0.23$, $P = 0.402$), or Novel ($r = 0.05$, $P = 0.847$). Data are mean ± s.e.m.; paired points represent mice. Paired comparisons used two-sided $t$ tests with Holm adjustment. All reported paired comparison $P$ values are adjusted; Pearson correlation $P$ values are unadjusted.

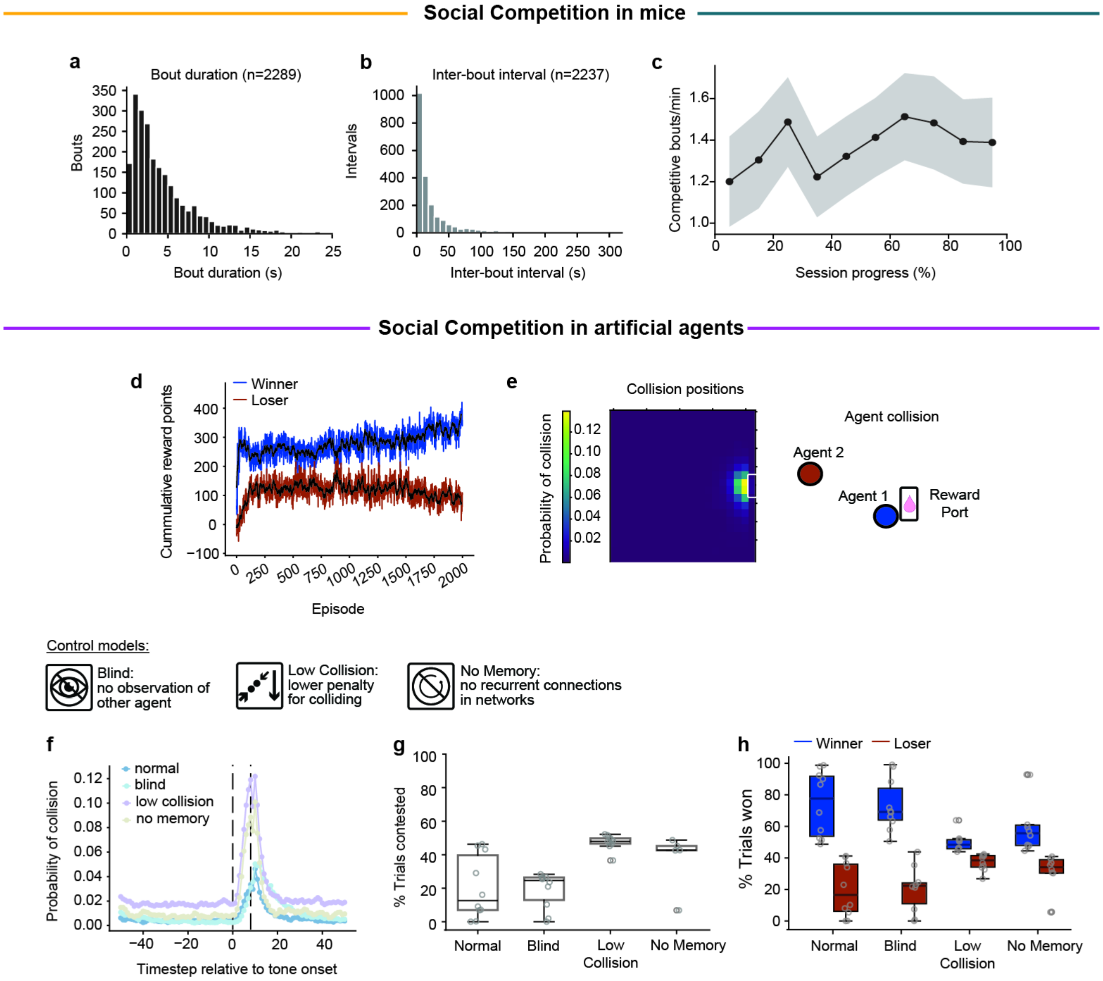


**Supplementary Fig 4 | Behavior during social competition in mice and agents**

**a.** Distribution of competitive bout durations in mice (2,289 bouts from 53 sessions, 25 mice). **b.** Distribution of intervals between successive competitive bouts (2,237 intervals from 53 sessions, 25 mice). **c.** Competitive bout frequency across session progress, divided into ten equal portions of each session (53 sessions). The line shows the session mean; shading indicates s.e.m. **d.** Cumulative reward points earned by winning and losing agents across training episodes. **e.** Schematic of two agents approaching the reward port and heatmap showing the spatial distribution of agent collisions. The control models were Normal, Blind (agents cannot observe one another), Low Collision (reduced collision penalty) and No Memory (no recurrent network connections). **f.** Probability of agent collision around tone onset for each control model. **g.** Percentage of trials contested in each control model. **h.** Percentage of trials won by winner and loser agents in each control model. Model results in **d–h** summarize 10 simulations per condition; points in **g** and **h** represent individual simulation averages.

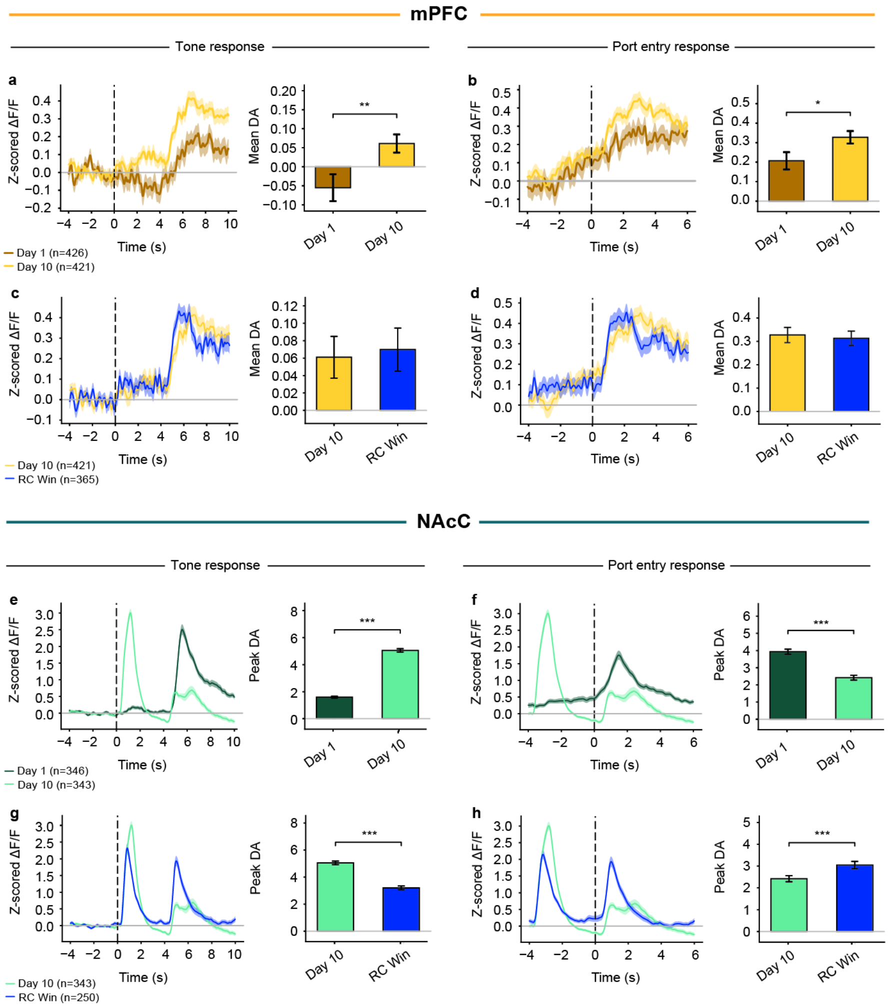


**Supplementary Fig. 5 | Dopamine responses during reward training and social competition.** **a,** Tone-aligned medial prefrontal cortex (mPFC) dopamine responses on training days 1 and 10 (426 and 421 trials from 15 mice). Mean tone responses differed between days ($z = 2.761$, adjusted $P = 0.00577$). **b,** Corresponding port entry-aligned responses and mean amplitudes ($z = 2.262$, adjusted $P = 0.0237$). **c,** Tone responses on training day 10 versus winning social competition trials (421 and 365 trials from 15 mice; $z = 0.259$, adjusted $P = 0.796$). **d,** Corresponding port entry responses ($z = -0.988$, adjusted $P = 0.323$). **e,** Tone-aligned nucleus accumbens (NAc) dopamine responses on training days 1 and 10 (346 and 343 trials from 10 mice). Peak tone responses differed between days ($z = 27.335$, adjusted $P = 1.65 \times 10^{-164}$). **f,** Corresponding port entry responses and peak amplitudes ($z = -7.723$, adjusted $P = 1.13 \times 10^{-14}$). **g,** Peak NAc tone responses on training day 10 versus winning competition trials (343 and 250 trials from 10 mice; $z = -7.781$, adjusted $P = 7.19 \times 10^{-15}$). **h,** Corresponding port entry responses ($z = 3.663$, adjusted $P = 0.000249$). Traces and bars show mean ± s.e.m. across trials. Statistical comparisons used mixed-model Wald $z$ tests with mouse identity as a random intercept; reported $P$ values are false discovery rate adjusted.

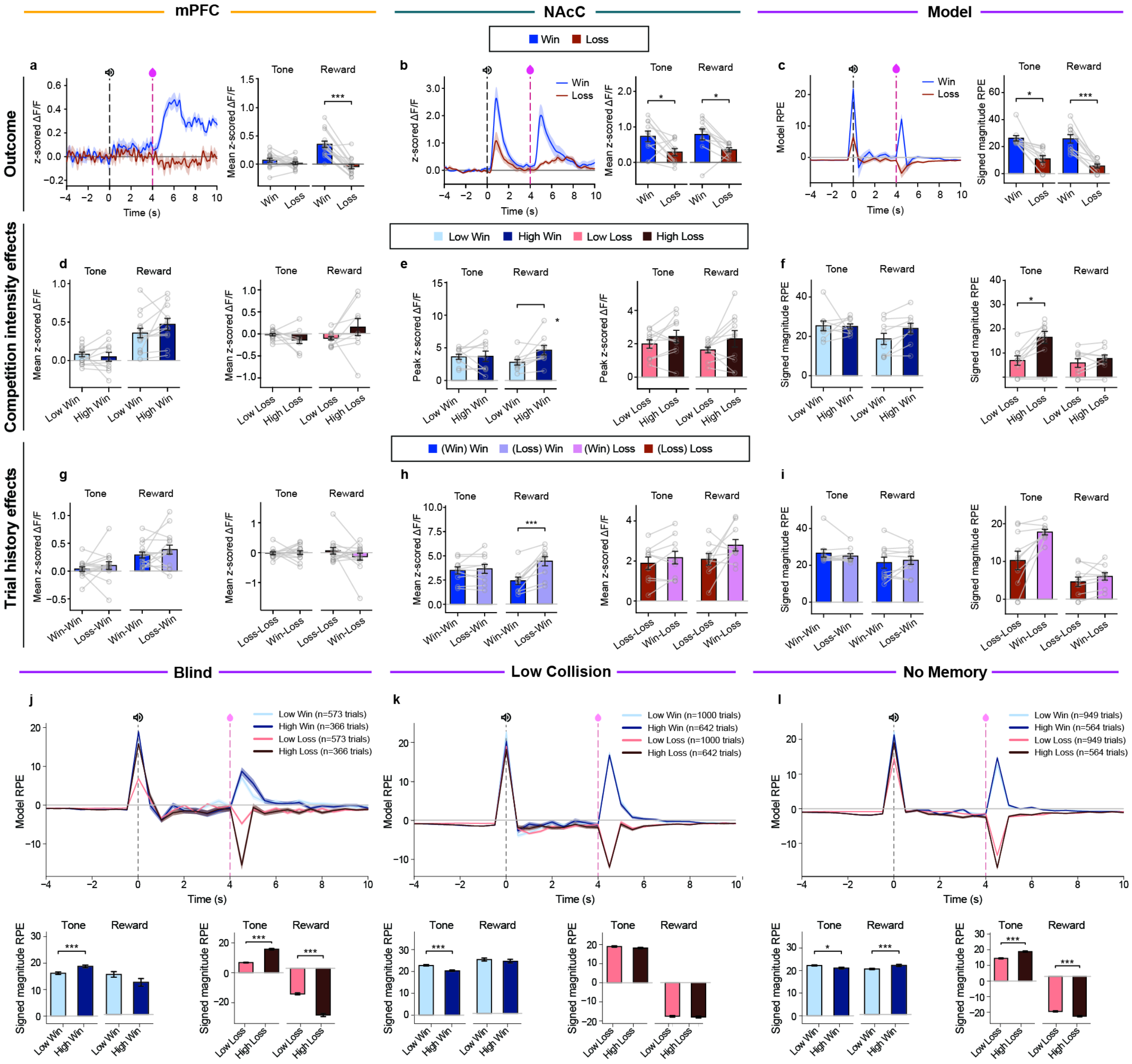



**Supplementary Fig. 6 | Social competition dopamine signals per mouse and reward prediction errors in control models. a–c, Outcome effects.** Tone-aligned responses for wins and losses in medial prefrontal cortex (mPFC) mice (**a**), nucleus accumbens (NAc) mice (**b**) and standard-model agents (**c**). Adjacent bars summarize tone and reward responses. **a,** mPFC responses differed between wins and losses at tone (365/319 trials; Wald $z = -2.10$, $P = 0.0360$) and reward ($z = -7.40$, $P = 1.37 \times 10^{-13}$). **b,** NAc responses differed at tone (250/198 trials; $z = -8.33$, $P = 8.28 \times 10^{-17}$) and reward ($z = -6.84$, $P = 7.84 \times 10^{-12}$). **c,** Standard-model reward prediction errors (RPEs) differed at tone (901/901 agent-trials; $z = -13.87$, $P = 4.53 \times 10^{-43}$) and reward ($z = -42.91$, $P < 10^{-300}$). **d–f, Competition intensity effects.** Responses during low and high competition, separated by win or loss. **d,** mPFC responses. **e,** NAc reward responses differed between low and high competition after wins (183/47 trials; $z = 2.76$, $P = 0.00586$) and losses (156/22 trials; $z = 3.17$, $P = 0.00305$). **f,** Standard-model RPEs differed between low and high competition after wins (481/451 agent-trials) at tone ($z = -4.64$, $P = 8.79 \times 10^{-6}$) and reward ($z = 2.20$, $P = 0.0312$), and after losses (481/451 agent-trials) at tone ($z = 6.07$, $P = 4.38 \times 10^{-9}$) and reward ($z = -2.23$, $P = 0.0312$). **g–i, Trial history effects.** Responses grouped by current and preceding outcome. Parentheses indicate the preceding outcome. **g,** mPFC responses. **h,** NAc reward responses differed between (Win) Win and (Loss) Win (153/57 trials; $z = 5.62$, $P = 3.83 \times 10^{-8}$) and between (Win) Loss and (Loss) Loss (65/121 trials; $z = -2.17$, $P = 0.0297$). **i,** Standard-model tone RPEs differed between (Win) Win and (Loss) Win (784/800 agent-trials; $z = -2.29$, $P = 0.0312$) and between (Loss) Loss and (Win) Loss (784/799 agent-trials; $z = 2.83$, $P = 0.00933$). Reward RPEs also differed for the latter comparison ($z = -2.65$, $P = 0.0136$). **j–l, Model controls.** Tone-aligned RPEs for low and high competition wins and losses in Blind (**j**), Low Collision (**k**) and No Memory (**l**) agents. **j,** Blind-model tone RPEs differed between low and high competition after wins (573/366 agent-trials; $z = 3.98$, $P = 0.000137$) and losses (573/366 agent-trials; $z = 12.06$, $P = 8.82 \times 10^{-33}$); reward RPEs differed after losses ($z = -8.77$, $P = 5.95 \times 10^{-18}$). **k,** Low Collision tone RPEs differed after wins (1,000/642 agent-trials; $z = -6.04$, $P = 5.00 \times 10^{-9}$). **l,** No Memory tone and reward RPEs differed after wins (949/564 agent-trials; tone: $z = -2.30$, $P = 0.0359$; reward: $z = 3.87$, $P = 0.000220$) and losses (949/564 agent-trials; tone: $z = 11.24$, $P = 1.28 \times 10^{-28}$; reward: $z = -5.68$, $P = 3.46 \times 10^{-8}$). Blind removes observation of the other agent, Low Collision reduces the collision penalty, and No Memory removes recurrent network connections. Dashed lines mark tone onset (0 s) and reward (4 s). Traces and bars show mean ± s.e.m. mPFC bars show mean fluorescence, NAc bars show peak fluorescence, and model bars show signed extremum RPE. Data comprise 15 mPFC mice, 10 NAc mice and 20 agents from 10 runs per model condition. Statistical comparisons used two-sided linear mixed-effects model contrasts on individual trials, with mouse or agent random intercepts. Test statistics are Wald $z$ values; all reported $P$ values were adjusted using the Benjamini–Hochberg false discovery rate method.

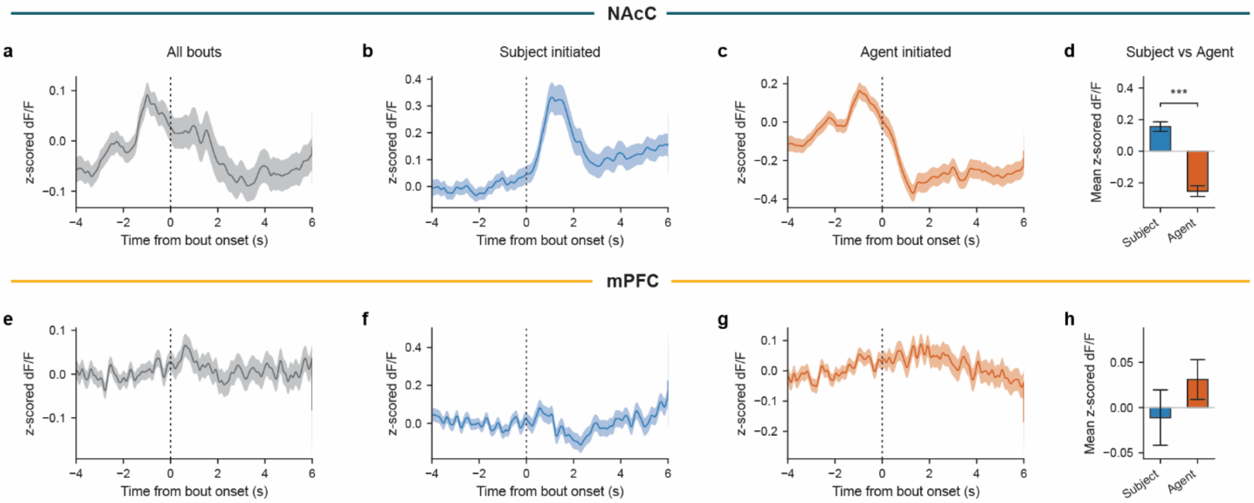


**Supplementary Figure 7 | Dopamine responses to competition bouts during inter-trial intervals.** **a–d,** NAcC. **e–h,** mPFC. Bout onset–aligned, z-scored ΔF/F traces show all bouts (**a, e**), subject-initiated bouts (**b, f**), and social agent–initiated bouts (**c, g**). Lines and shading represent the mean ± s.e.m. across bouts; dotted lines mark bout onset. **d, h,** Mean z-scored ΔF/F during the 0–5 s after bout onset, grouped by initiator. In NAc, the response was greater for subject-initiated than agent-initiated bouts (630 and 560 bouts, respectively; 31 mice; mixed-model contrast, $P = 1.65 \times 10^{-21}$). The difference in mPFC was not significant (487 and 598 bouts, respectively; 41 mice; $P = 0.0552$). Bar plots show mean ± s.e.m.; reported *P* values are Benjamini–Hochberg adjusted.

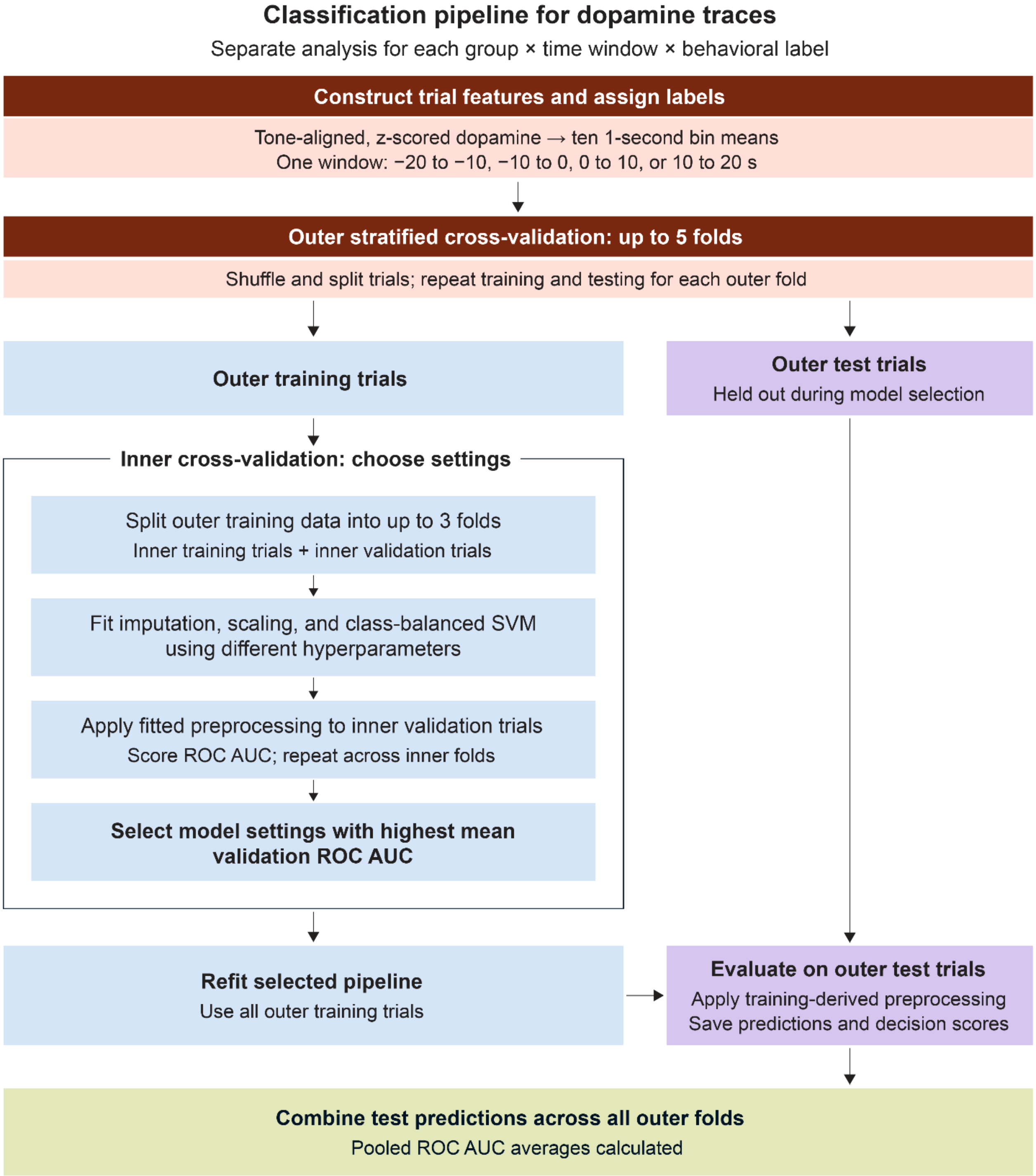


**Supplementary Figure 8: Pipeline for supervised classifier using dopamine traces.** Diagram describing validation and hyperparameter selection used for the support vector machine (SVM) classifiers performed for predicting outcome or competition intensity in Figure 5 results.
